# Comparison of antibody-targeted and cancer cell membrane-coated nanoparticles for doxorubicin delivery to triple-negative breast cancer

**DOI:** 10.64898/2026.12.10.772908

**Authors:** George C. Kramarenko, Chitran Roy Chowdhury, Rosa M. Guerra, Kejian Li, Eric H. Sterin, Nikos D. Demetriou, Mackenzie A. Scully, Elise C. Hoover, Sriram P. Tendulkar, Alex D. Sawyers, Liyun Wang, Emily S. Day

**Affiliations:** Department of Biomedical Engineering, University of Delaware, Newark, DE; Department of Chemical & Biomolecular Engineering, University of Delaware, Newark, DE; Department of Mechanical Engineering, University of Delaware, Newark, DE; Department of Materials Science & Engineering, University of Delaware, Newark, DE; Cawley Center for Translational Cancer Research, Helen F. Graham Cancer Center and Research Institute, Newark, DE

## Abstract

Triple-negative breast cancer (TNBC) and its metastatic progression are difficult to treat, with systemic chemotherapy having limited curative success. To improve treatment outcomes and reduce off-target toxicity, researchers have developed a variety of targeted drug carriers using antibody-coated and cell membrane-coated nanoparticles (NPs). However, there is a knowledge gap regarding which NP surface engineering strategy enables the greatest tumor targeting and therapeutic efficacy. To address this question, we comprehensively compared unmodified doxorubicin (DOX)-loaded polymer NPs against NPs coated with Frizzled7 antibodies (FZD7 NPs) or TNBC cell-derived plasma membranes (CCNPs). *In vitro*, both FZD7 NPs and CCNPs had greater uptake by TNBC cells and more potent cytotoxic effects than uncoated NPs, with CCNPs consistently outperforming FZD7 NPs. These results were confirmed in orthotopic murine TNBC models, where CCNPs accumulated in tumors and inhibited their growth significantly better than FZD7 NPs and unmodified NPs. Further studies in mice with intratibial TNBC lesions mimicking bone metastasis showed that CCNPs target tumor-bearing bone more efficiently than unmodified NPs and substantially reduce tumor burden compared to untreated mice. Across all studies, CCNPs displayed superior therapeutic performance relative to both unmodified and antibody-conjugated NPs without inducing detectable systemic toxicity. These findings demonstrate that biomimetic membrane functionalization provides a robust strategy to enhance NP tumor targeting and therapeutic delivery, supporting CCNPs as a promising platform for the treatment of primary and metastatic TNBC.

## 1. Introduction

Breast cancer is the second most common cancer in women in the United States, accounting for about 30% of all new female cancers per year.^1^ Approximately 20% of all breast cancer cases are triple-negative breast cancer (TNBC), which is associated with early relapse and high metastasis and mortality rates.^2, 3^ Unlike other subtypes of breast cancer, TNBC lacks expression of the estrogen receptor, progesterone receptor, and human epidermal growth factor receptor 2, making it unsusceptible to therapies that utilize these receptors for cellular binding.^4^ Standard treatment for TNBC includes surgery, radiation, and chemotherapy, which can be debilitating and lead to severe off-target effects with associated morbidity.^5, 6^ The lack of safe and effective treatments for TNBC make it critical to develop novel targeted therapies for this aggressive disease.

One promising strategy to target and treat TNBC is to coat drug-loaded nanoparticles (NPs) with antibodies against receptors that are upregulated on TNBC cells compared to non-cancerous cells, such as Frizzled 7 (FZD7), which is amplified in ∼70% of TNBC **(Scheme 1A)**.^7^ We previously demonstrated that both inorganic NPs^8-11^ and polymeric NPs^12^ coated with FZD7 antibodies can effectively target TNBC to enhance the efficacy of delivered gene regulatory or chemotherapeutic agents. While these NPs (and other antibody-targeted NPs) offer the advantage of strong target cell engagement through multivalent binding, they can be limited by heterogeneous receptor expression across individual cancer cells or between patients.^13-15^ An alternative approach to target NPs to TNBC is to coat their surface with TNBC cell-derived plasma membranes (**Scheme 1B**).^14, 16-21^ By cloaking NPs with the full suite of lipids, proteins, and receptors from natural cancer cell membranes, the NPs are disguised as “self,” minimizing macrophage-mediated clearance and extending circulation time.^16^ The wrapped NPs also display numerous cell adhesion molecules that allow them to bind homotypic cancer cells in primary tumors and metastatic lesions, even if the cells have heterogenous receptor expression.^16^

**Scheme 1.**
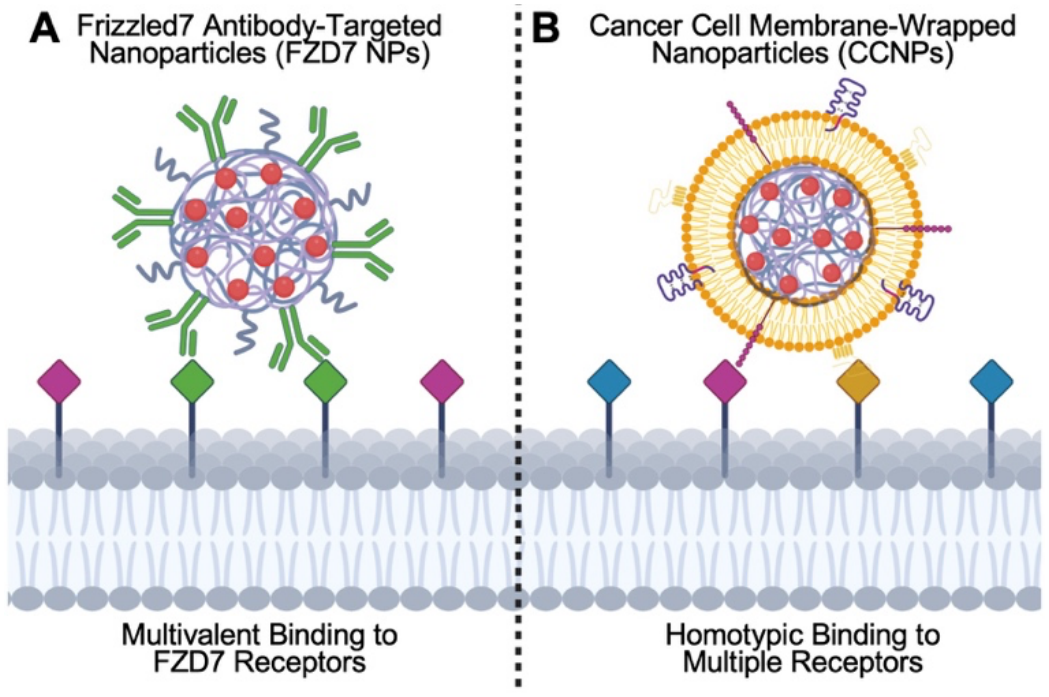
Comparison of the cellular binding of antibody-coated versus cell membrane-coated nanoparticles. (A) NPs coated with FZD7 antibodies enable multivalent binding to FZD7 receptors on TNBC cells. (B) NPs coated with TNBC cell-derived membranes interact with multiple receptors on TNBC cells via membrane-embedded proteins. Created in BioRender. Kramarenko, G. (2026) https://BioRender.com/yh50ocf.

Our prior studies in tumor-bearing mice showed FZD7-targeted NPs exhibit significantly greater accumulation in primary TNBC tumors and lung metastatic lesions than NPs that lack FZD7 antibodies.^10^ Likewise, we reported that TNBC cancer cell membrane-wrapped NPs (CCNPs) exhibit ∼2X higher accumulation in TNBC tumors than unwrapped NPs.^20^ To advance the field, it is critical to directly compare these targeting strategies to reveal which surface engineering approach offers more promise for increasing drug delivery to TNBC to improve patient outcomes. In this work we loaded poly(lactic-co-glycolic acid) (PLGA) NPs with doxorubicin (DOX), a potent anthracycline chemotherapeutic often used to treat TNBC,^22, 23^ and coated these NPs with FZD7 antibodies or TNBC cell membranes. The FZD7 NPs and CCNPs were tested in numerous *in vitro* and *in vivo* models to compare their ability to target TNBC and improve DOX chemotherapy of primary tumors and bone metastases. Across all models, CCNPs consistently elevated delivery relative to FZD7 NPs, with a corresponding improvement in tumor growth inhibition. These results suggest the combined immune evasion and multi-receptor targeting enabled by membrane cloaks is superior to the single-receptor targeting enabled by antibodies as an NP surface engineering design strategy for targeted chemotherapy of TNBC.

## 2. Materials and methods

### 2.1 Synthesis of DOX-loaded PLGA NPs (Bare NPs)

To form DOX-loaded NPs (Bare NPs) that would later serve as the core for CCNPs, 1 mg/mL DOX-HCl dissolved in dimethylsulfoxide (DMSO) was mixed with 2 mg/mL of a polymer blend consisting of a 3:1 volumetric ratio of PLGA (39.5 kDa, LACTEL Absorbable Polymers) to methoxy-poly(ethylene glycol) (PEG, 5 kDa)-PLGA (30 kDa) (NanoSoft Polymers) dissolved in dichloromethane (DCM). This solution was added dropwise to 0.25% polyvinyl alcohol (Sigma) at a 1:3 volumetric ratio while stirring. The emulsion was probe sonicated for 60 s on ice and stirred overnight to allow for DCM evaporation. Next, the NPs were concentrated in 10 kDa molecular weight cutoff (MWCO) filter vials (Sigma) (3,200g × 30 min) and washed once with deionized (DI) water in the filter vials, then purified twice more via pelleting at 20,000g for 15 min and resuspending in Milli-Q water. The same protocol was used to form the core NPs for making antibody-conjugated NPs, except that poly(lactic-co-glycolic acid)-poly(ethylene glycol)-maleimide (PLGA-PEG-MAL) was substituted for methoxy-PEG-PLGA. This allowed for antibody attachment to the NPs via thiol-maleimide chemistry as described below.^24^ For experiments evaluating NP cell uptake or biodistribution, NPs were made using 20% Cy5-PLGA (30-55 kDa, 50:50 LA:GA, PolySciTech Akina, Inc.) in the total PLGA.

### 2.2 FZD7 NP Synthesis

Rabbit anti-FZD7 antibodies (LS-C383580, LSBio) that are cross-reactive with human and mouse FZD7 were modified with tris(2-carboxyethyl)phosphine (TCEP) to form free thiols along the antibody backbone, allowing for subsequent binding to maleimide groups on PLGA-PEG-Mal NPs. Antibody thiolation consisted of incubating antibodies in 100X molar excess of TCEP in phosphate buffered saline (PBS) containing 2 mM EDTA for 1 h at 37 °C shaking at 300 rpm. Antibodies were washed twice with PBS to remove excess TCEP by concentrating in 100 kDa Corning Spin-X UF tubes at 12,000g for 10 min at 4 °C. To conjugate antibodies to PLGA-PEG-Mal NPs, 5 μg of thiol-modified FZD7 antibodies (FZD7-SH) were added per mg of NP and vortexed. Next, 5 kDa methoxy-poly(ethylene glycol)-thiol (mPEG-SH, Laysan) was added at a final concentration of 20 µM. The solution was vortexed at 300 rpm for 2 h at room temperature (RT), followed by overnight incubation at 4 °C. Antibody modified NPs were separated from unconjugated FZD7-SH and mPEG-SH by centrifuging for 15 min at 20,000g at 4 °C to pellet NPs and aspirating the supernatants. NP pellets were resuspended in Milli-Q water and washed twice more.

### 2.3 Cell Culture

4T1 and 4T1-Luc2 murine mammary breast cancer cells were cultured in Roswell Park Memorial Institute-1640 (RPMI-1640) medium supplemented with 10% fetal bovine serum (FBS; Gemini Bio) and 1% penicillin-streptomycin (penstrep) in T-75 or T-300 flasks. MDA-MB-231 human TNBC cells (ATCC) were maintained in Dulbecco’s Modified Eagle Medium (DMEM) with 10% FBS and 1% penstrep. All cells were cultured at 37 °C in a humidified 5% CO_2_ incubator and passaged at 80-90% confluency using 0.25% trypsin-ethylenediaminetetraacetic acid (EDTA). Cells were centrifuged (300g, 5 min), suspended in complete medium, counted with a hemocytometer, and seeded at the desired density for experiments or plated into T-300 flasks prior to membrane collection.

### 2.4 Cell Membrane Extraction

Cell membranes were collected from source cells to match the target cell type in each experiment (i.e., 4T1 cells were used as the membrane source when making CCNPs to target 4T1s and MDA-MB-231 cells were used as the membrane source when making CCNPs to target MDA-MB-231s). To collect membranes, cells were grown to 80% confluency in T-300 flasks, washed with PBS, and detached by adding 5 mL of 0.25% trypsin-EDTA for 5 min. Once lifted, trypsin-EDTA was neutralized by adding 12 mL of complete media and the cell suspension was centrifuged (300 rcf, 5 min) to obtain a cell pellet. Cells were washed and pelleted 3 times in ice cold PBS. The cell pellet was then resuspended in 1 mL of hypotonic lysis buffer (consisting of 20 mM UltraPure 1 M Tris-HCl Buffer, pH 7.5 (ThermoFisher), 10 mM KCl (Sigma-Aldrich), 2 mM MgCl_2_ (Sigma-Aldrich) and 10 μL of Halt Protease Inhibitor Cocktail, EDTA-free (100×) (Thermo-Fisher)) and left on ice for 15 min. The cell suspension was transferred to a Dounce Tissue Grinder (Kimble) and homogenized by completing 30 passes with 2 different size pestles (A & B). The cell homogenate was centrifuged at 1,000 rcf for 10 min at 4 °C to pellet nuclear content. The supernatant was collected and the pellet was resuspended in the same hypotonic lysis buffer solution and subjected to another round of homogenization and centrifugation. The pellet obtained at this step was discarded while the supernatant was collected and combined with the initial supernatant. The supernatants were then centrifuged at 10,000g for 10 min at 4 °C and the pellets (mitochondrial pellets) discarded. The supernatant containing cell membrane fragments and cytosolic proteins was collected and centrifuged at 40,000 rpm for 90 min at 4 °C (Beckman Optima MAX Benchtop Ultracentrifuge). After centrifugation, cytosolic components in the supernatant were aspirated and the pellet consisting of cell membrane fragments was resuspended in Milli-Q water. Cell membranes were extruded at RT through a 400 nm polycarbonate filter using a mini extruder (Avanti Polar Lipids) for 11 passes to produce cell membrane vesicles.

### 2.5 CCNP Synthesis

To synthesize CCNPs, DOX-loaded Bare NPs and membrane vesicles derived from either 4T1 or MDA-MB-231 cells (as appropriate for the experiment) were combined at a 1:2 ratio based on the concentration of each determined by nanoparticle tracking analysis (NTA) using a NanoSight NS300 instrument (Malvern Panalytical). The solution was extruded at RT through a 400 nm polycarbonate filter using an Avanti mini extruder for 11 passes to form CCNPs. Following extrusion, CCNPs were centrifuged for 15 min at 20,000g at 4 °C to remove any excess membranes and resuspended in Milli-Q water for characterization or in PBS for experimental studies.

### 2.6 Characterization of NP Physicochemical Properties

The hydrodynamic diameter and concentration (particles/mL) of uncoated NPs, FZD7 NPs, CCNPs, and cell membrane vesicles were measured using a NanoSight NS300 NTA. NP samples or cell membrane vesicles were prepared for NTA measurement by diluting 1000x in Milli-Q water. Samples were loaded in an automated syringe pump with an injection speed of 50 A.U. and particles were visualized in three 30 s recorded videos where the detection threshold was set to maximize red crosses without having greater than 4 blue crosses. The average of 3 videos was used to obtain mean particle size and concentration. The zeta potential of each sample was measured via electrophoretic light scattering (ELS) using an Anton Paar Litesizer 500. Samples were prepared to a 1:50 dilution in Milli-Q water. Transmission electron micrographs were acquired using a Zeiss Libra 120 transmission electron microscope (TEM) to assess NP or cell membrane vesicle morphology. Samples were prepared at equal concentrations in small volumes on hydrophilic carbon-coated 400-mesh copper grids, negatively stained with 2% uranyl acetate, and dried prior to imaging. Imaging was performed with support from the Delaware BioImaging Center.

### 2.7 Antibody Loading Quantification on FZD7 NPs

Antibody loading on FZD7 NPs was determined by a solution-based enzyme-linked immunosorbent assay (ELISA).^12, 25^ FZD7 NPs were incubated with 10 µg/mL Alexa Fluor 488-labeled goat anti-rabbit IgG (ThermoFisher) in PBS supplemented with 3% bovine serum albumin (3% PBSA) for 1 h at RT. Then, samples were centrifuged three times at 20,000g for 15 min to remove any unbound secondary antibodies in the supernatant, with pellets resuspended in 3% PBSA. Absorbance at 488 nm was measured using a Synergy H1 plate reader and quantified against a standard curve of Alexa Fluor 488-conjugated goat anti-rabbit IgG to determine the number of antibodies per NP, where NP concentration was measured by NTA.

### 2.8 Protein Characterization on CCNPs and FZD7 NPs via Sodium Dodecyl Sulfate-Polyacrylamide Gel Electrophoresis (SDS-PAGE)

SDS-PAGE was performed to characterize proteins in samples of CCNPs, 4T1 whole cell lysate, cell nuclear components, mitochondrial components, and cytosolic content that were collected during membrane production and stored on ice. Samples of unmodified FZD7 antibodies, thiolated FZD7 antibodies (FZD-SH) and FZD7 NPs were also analyzed. Protein concentration in each sample was measured with a NanoDrop One (Thermofisher), then 30 μg of protein from each sample was diluted in 1× PBS and 4× Bolt LDS Sample Buffer and denatured for 10 min at 70 °C while vortexing at 400 rpm. Samples were cooled on ice, loaded onto a Bolt™ 8%, Bis-Tris Mini Protein Gel in Bolt™ MOPS SDS Running Buffer, and run (65 min, 120 V). The gel was removed from the cassette, rinsed thrice with reverse osmosis (RO) water, and stained with SimplyBlue™ Safestain for 1 h. Lastly, the gel was washed with RO water, rocked in fresh RO water overnight, and imaged.

### 2.9 DOX Loading and Release from NPs

To measure DOX encapsulation in NPs, 1 mg of NPs was added to 310 μL of DMSO and the tubes were placed horizontally on a rocker at RT for 30 min. The tubes were then sonicated in a water bath for 20 min. NP sample was added in 100 μL triplicates to a 96-well black bottom plate with a standard curve of DOX serially diluted in DMSO and also plated in 100 μL volumes. The fluorescence of the standard curve and samples were recorded at 480 nm excitation/590 nm emission on a Synergy H1 plate reader. Loading capacity (LC, μg DOX/mg polymer) of the NPs was calculated as follows: LC = (mass of DOX encapsulated in NPs)/(total NP mass).

Drug release profiles were determined by incubating 1 mg of NPs in 1 mL of either storage (pH 7.4 Milli-Q water, 4 °C) or tumor microenvironment-relevant (pH 5.5 PBS, 37 °C, 100 rpm) conditions. At specified time points (1, 2, 4, 16, and 24 h), samples were centrifuged at 20,000 rcf for 15 min, and the supernatant containing released DOX was collected for analysis. DOX fluorescence in supernatant aliquots (100 µL) was quantified using a Synergy H1 plate reader and compared to condition-matched DOX standard curves. All measurements were performed in triplicate.

### 2.10 NP Cellular Binding and Uptake

Cellular interactions of Cy5-labeled NPs were assessed by confocal microscopy. 4T1 cells were plated at 1X10^4^ cells per well in four-well chambered cover glass (Cellvis), incubated overnight, and then treated with Cy5-labeled Bare NPs, FZD7 NPs, or CCNPs (made using 4T1 membrane coatings) at equal fluorescence signal (median fluorescence intensity, MFI = 12,000) for 24 h. The cells were then washed thrice with PBS to remove unbound NPs, fixed with 4% paraformaldehyde for 15 min at RT, and washed 3 times with PBS. Fixed cells were permeabilized with 0.1% Triton-X-100 and incubated in 1% PBSA for 30 min at RT. Cells were stained with CellTracker Green chloromethyl fluorescein diacetate (CMFDA, excitation 492 nm, emission 517 nm) prepared per the manufacturer’s instructions for 1 h at RT. Cells were washed three times with PBS for 5 min on a rocker, followed by nuclear staining with 4′,6-diamidino-2-phenylindole (DAPI; excitation/emission: 365/465 nm) for 10 min at RT. After incubation, cells were washed three additional times with PBS for 5 min on a rocker. Prior to imaging, 500 µL of 1× PBS was added to each well, and samples were imaged at 63X using a Zeiss LSM880 confocal microscope.

Cellular uptake was also assessed via flow cytometry. 4T1 cells plated at 1X10^5^ cells in a 12-well plate were incubated overnight, treated with Cy5-labeled Bare NPs, FZD7 NPs, or CCNPs at equal fluorescence signal (MFI = 12,000) for 24 h, then washed thrice with PBS to remove unbound NPs. Cells were lifted with trypsin, neutralized in Dulbecco’s PBS (DPBS), and transferred to Eppendorf tubes. Samples were analyzed using an Acea Novocyte 2060 flow cytometer under the APC channel (excitation 640 nm; emission 675/30 nm) to detect Cy5 signal from the NPs. Density plots showing forward and side scatter data were used to make a primary gate for the cell population, excluding debris. To process the data, Cy5 MFI was averaged in triplicate and NP treatment groups were normalized to the non-treated group. Experiments were performed in triplicate and statistical differences between groups were determined by one-way ANOVA with post hoc Tukey.

### 2.11 Assessment of Metabolic Activity in NP-Treated Cells

The impact of free DOX or NP treatments on cell metabolic activity was measured by alamarBlue™ (ThermoFisher) assay. 4T1 cells were plated at 5X10^3^ cells per well in a 96 well plate and incubated overnight. Cells were treated for 24 h in complete cell culture medium with PBS control or with free DOX or DOX-loaded Bare NPs, FZD7 NPs or CCNPs at doses of 5 μM, 10 μM, or 20 μM DOX. After 24 h, treatments were aspirated and cells were washed twice with PBS. Cells were incubated with 1X alamarBlue™ per the manufacturer’s instructions for 2 h at 37 °C. Following this, fluorescence was measured using a Synergy H1 plate reader (excitation 560 nm; emission 590 nm). These experiments were performed in triplicate and statistically analyzed by one-way ANOVA with post hoc Tukey.

### 2.12 Evaluation of DNA Damage in NP-Treated Cells

DOX-induced cell death mechanisms were evaluated in a human TNBC cell line by quantifying H2A.X phosphorylation at serine 139 using an H2A.X Phosphorylation Assay Flow Cytometry Kit (Sigma-Aldrich). MDA-MB-231 cells were seeded at 1 × 10^5^ cells per well in a 12-well plate in complete DMEM and incubated overnight. Cells were treated with PBS control, free DOX, or DOX-loaded Bare NPs, FZD7 NPs, or CCNPs at 10 μM for 24 h. Next, cells were washed twice with PBS to remove unbound treatment and trypsin-EDTA was added to lift cells. Cells were centrifuged for 5 min at 300g at RT and washed with PBS twice. Next, cells were fixed, permeabilized for 20 min, and incubated for 20 min with either FITC conjugated anti-phospho-H2A.X or normal mouse IgG antibodies provided in the kit per the manufacturer’s instructions. Cell samples were washed twice using a wash solution provided by the manufacturer to remove any unbound antibodies. Samples were resuspended in PBS and analyzed using an Acea NovoCyte 2060 flow cytometer under the FITC channel (488 nm excitation/530 nm emission). Density plots showing forward and side scatter data were used to make a primary gate to demonstrate the cell population while excluding debris. Experiments were performed in triplicate and significance between groups was determined by one-way ANOVA with post hoc Tukey.

### 2.13 NP Biocompatibility *In Vivo*

*In vivo* studies were performed under an animal use protocol (AUP 1430) approved by the Institutional Animal Care and Use Committee of the University of Delaware. Safety was first assessed in healthy mice to confirm the treatments were well tolerated before commencing therapeutic studies in tumor-bearing mice. For the biosafety studies, 25 female immune competent Balb/cJ mice, approximately 6 weeks old, were purchased from Jackson Laboratory and housed for at least 1 week to acclimate before experimental procedures. Mice were treated via tail vein injection, once per week for 4 weeks, with saline or 2 mg/kg DOX administered freely or within Bare NPs, FZD7 NPs, or CCNPs (n=5 per group). The body weight of mice was measured once per week for the study duration. At the study end, peripheral blood was collected in K2/EDTA Microtainer Blood Collector tubes (BD) via submandibular puncture. Mice were euthanized via CO_2_ asphyxiation followed by cervical dislocation. Organs including livers, spleens, hearts, lungs, and kidneys were dissected and weighed. Organs were fixed in 4% paraformaldehyde, embedded in paraffin, and sectioned. Tissue sections were stained with hematoxylin and eosin (H&E) and imaged with an EVOS M5000 microscope.

Collected blood was analyzed using a VetScan HM5 Hematology Analyzer (Abaxis) to determine counts of red blood cells (RBC), white blood cells (WBC), and platelets. Alanine Transaminase (ALT) and Aspartate Aminotransferase (AST) liver enzymes in blood were measured to detect any signs of liver damage. For this, collected blood was centrifuged at 2,000g for 10 min at 4 °C. The resulting supernatant is the plasma component of blood and was collected to assess ALT and AST using a Mouse ALT ELISA Kit (Abcam) and Mouse AST ELISA kit (Abcam), respectively. Briefly, plasma samples were mixed with capture and detector antibody cocktail as provided with the kit for 1 h at RT per manufacturer’s instructions. Samples were washed and incubated with the provided TMB development solution for 10 min. Lastly, a stop solution was added and the absorbance at 450 nm was measured on a BioTek Synergy H1 plate reader.

### 2.14 *In Vivo* Orthotopic Tumor Model

Female Balb/cJ mice, ∼6 weeks old, were purchased from Jackson Laboratory. Mice were fed a low chlorophyll diet to minimize tissue autofluorescence and housed for at least 1 week before being subjected to experimental procedures. Before tumor inoculation surgery, luciferase-expressing 4T1-Luc2 cells were prepared at a concentration of 1 × 10^5^ cells per 50 μL in sterile PBS and kept on ice. Mice were weighed, anesthetized using 2% isoflurane, and injected intraperitoneally with buprenorphine at 0.1 mg/kg. Mice were placed in a nose cone belly up with ophthalmic ointment over the eyes and sedation was confirmed by lack of movement in response to a toe pinch. The surgical site was sterilized using 3 rounds of alternating ethanol and chlorhexidine scrubs. A scalpel blade (MidWestVetSupply) was used to make a longitudinal incision along the fourth inguinal mammary fat pad between the fourth nipple and the midline. A sterile cotton swab soaked in PBS was inserted into the incision area to create a small pocket at the opening. Next, curved tweezers were used to expose the mammary fat pad and the cell suspension was slowly injected into the base. After inoculation, the fat pad was slowly released and the skin at the incision site was pinched together and sealed with Vetbond surgical glue. Mice were placed in a heated recovery cage and monitored until awake and mobile before being transferred to their original housing cages.

Tumor growth was monitored by measuring luminescence using an IVIS Lumina III Imaging System (PerkinElmer). For IVIS imaging, mice were weighed, anesthetized with 2-3% isoflurane in oxygen, and injected intraperitoneally with D-luciferin (Biotium) at 150 mg/kg body weight 10 min prior to imaging. Tumor length and width were measured twice per week using digital Vernier calipers. Mice were humanely euthanized at the study endpoint or when tumor volume exceed ∼1,500 mm^3^ (as determined by 1/2 × length × width^2^).

### 2.15 NP Biodistribution in Mice with Orthotopic Tumors

Mammary fat pad inoculation of 4T1-Luc2 cells in 24 female Balb/cJ mice was performed as described above. When tumors were ∼100-200 mm^3^, mice were organized into study groups to equally distribute tumor volumes. Mice were injected via tail vein with 100 μL of saline, Cy5-labeled Bare NPs (2 mg), Cy5-labeled FZD7 NPs (2 mg), or Cy5-labeled CCNPs (2 mg). At ∼24 h post injection, mice were euthanized, and the heart, lungs, kidneys, livers, spleens, brains, and tumors were collected and placed in PBS. Excised tissues were immediately imaged *ex vivo* using an IVIS Lumina III with excitation/emission set at 620/670 nm to visualize Cy5 signal from NPs. The average radiant efficiency was measured for all tissues and quantified by normalizing the signal in each group to any autofluorescence present in the saline control. Differences in Cy5 signal (indicative of NP delivery) between groups were determined by one-way ANOVA with post hoc Tukey.

Fluorescence was also measured in homogenized tissues to corroborate IVIS data. For this, tumors and other organs were weighed and suspended in PBS at a standard concentration of 200 mg/mL. A VWR 200 Homogenizer was used to homogenize the tissues. Samples were plated at 200 μL per tissue per mouse in triplicate in a 96-well plate and Cy5 fluorescence measured using a Synergy H1 Microplate Reader (excitation 640 nm; emission 670 nm). The MFI per group was averaged and the signal per milligram of tissue was calculated by dividing the total tissue MFI by measured *ex vivo* weights. Average fluorescence per milligram tissue in each group was compared by one-way ANOVA with post hoc Tukey. The proportion of total NP signal across all excised tissues was plotted by dividing the tissue total MFI by the summation MFI of all tissues.

### 2.16 Therapeutic Efficacy Against Orthotopic TNBC Tumors

Orthotopic 4T1-Luc2 tumors were formed in 35 female Balb/cJ mice as described above and allowed to reach ∼100-200 mm^3^. Mice were treated once per week for 4 weeks via teil vein injection with saline or 2 mg/kg DOX in the forms of free DOX, DOX-loaded Bare NPs, DOX-loaded FZD7 NPs, and DOX-loaded CCNPs. Body weight and tumor width/length measurements were recorded twice per week. At the study conclusion, mice were humanely euthanized and the tumors, hearts, lungs, kidneys, spleens, and livers were excised and weighed. Tumors and lungs were prepared for histology by rinsing in PBS and then placed in embedding cassettes. Lungs were included in the analysis since orthotopic 4T1 tumors spontaneously metastasize to lung. The cassettes were incubated in 4% paraformaldehyde in PBS for 48 h while rocking at 4 °C. Following fixation, cassettes were rinsed 3 times with 70% ethanol for 15 min at 4 °C while rocking. Tissue cassettes were stored in 70% ethanol at 4 °C prior to histology. Fixed tissues were processed using an ASP6025 S Tissue Processor (Leica) and embedded with paraffin using a Milestone Medical HistoDream Embedding Center. Tissue blocks were created using ParaPro Blue paraffin (StatLab). Embedded tissues were cut into 5 μm slices using an RM 2125 rotary microtome (Leica).

Lung sections were deparaffinized twice in xylene for 10 min and rehydrated through graded ethanol rinses (100%, 90%, 70%, and 50%) for 5 min each, followed by three rinses in Milli-Q water for 3 min prior to hematoxylin staining and eosin counterstaining. H&E stained lung tissues were imaged using an EVOS M7000 and sections were assessed for their average metastasis area percentage [(metastasis area)/(total tissue area) X 100] using ImageJ software. Images were first subjected to color deconvolution using the H&E vector which separated hematoxylin and eosin color channels. The hematoxylin channel was chosen for analysis due to increased nuclear density and darker staining of metastatic lesions compared to healthy lung tissue. The hematoxylin image was converted to 8-bit grayscale, and a threshold was made to generate binary masks to facilitate the identification of metastatic regions. Total lung tissue area was determined via tracing the tissue perimeter using the Wand tool. Metastatic lesions were further confirmed based on histological morphology. This included increased cellularity and disruption of normal and organized alveolar architecture, which were manually outlined using the Freehand Selection tool. The region of metastasis was totalled and divided by the entire lung tissue area to determine the metastatic area percentage per sample. The average of samples per specimen were averaged per treatment group. Differences in mean metastatic area between groups were determined by one-way ANOVA with post hoc Tukey.

Tumor cell apoptosis and proliferation were assessed by staining for active caspase-3 (aCasp-3) and Ki67 using IHC detection kits (Cell Signaling). Following kit instructions, tumor sections were deparaffinized by incubating in three xylene washes for 5 min each, followed by rehydration through two graded ethanol rinses (100%, 95%) for 10 min each, ending with 2 washes in Milli-Q water for 5 min. Next, antigen unmasking was performed by heating slides submersed in 1X citrate unmasking solution in a microwave. Once boiling was initiated, samples were incubated at a sub-boiling temperature of 95 °C for 10 min. After cooling 30 min, samples were washed thrice in Milli-Q water for 5 min each, incubated in 3% hydrogen peroxide for 10 min, and washed again twice in Milli-Q water for 5 min each. Next, sections were washed with wash buffer consisting of 1X Tris Buffered Saline with Tween^®^ 20 (TBST) for 5 min and then blocked with TBST 5% Normal Goat Serum (Cell Signaling) for 1 h. The blocking solution was removed and primary antibody diluted 1:400 was added to sections and incubated overnight. Sections were then washed in wash buffer thrice for 5 min each and incubated with the provided HRP-conjugated secondary antibodies for 30 min. Sections were washed thrice in wash buffer for 5 min each and the kit provided DAB chromogen diluent solution was applied for 5 min. After staining, sections were immersed twice in Milli-Q water and counterstained with hematoxylin (Cell Signaling) for 1 min, followed by 2 washes in Milli-Q water for 5 min each. Sections were dehydrated through two graded ethanol rinses (95% and 100%) for 10 sec each, followed by xylene rinsing under the same condition. Lastly, sections were mounted and sealed with coverslips and imaged using an EVOS M5000 imaging system.

The percentage of aCasp-3 and Ki67 positively stained cells in tumor sections were analyzed using QuPath imaging software. Images were imported into the software and a classifier was trained to distinguish between different cell types. This was accomplished using the click-and-drag tool to outline representative cells and assign them to specific categories. Stromal cells were excluded by labeling them as “Stroma,” while tumor cells were identified by selecting both positive and negative tumor cells and assigning them to the “Tumor” class. After training the classifier, a region containing a mixture of cell types was selected using the rectangle tool. Cell detection was then performed by navigating to Analyze > Cell Detection > Positive Cell Detection, with the optical density sum selected as the detection image. Once the analysis was completed, positive cells were indicated in red and negative cells in blue, and the percentage of positive cells was displayed in the annotation panel. The average of samples per specimen were averaged per treatment group. Differences in tumor cell apoptosis and proliferation between groups were determined by one-way ANOVA with post hoc Tukey.

### 2.17 Assessment of NP Targeting to TNBC Lesions in Bone

Since the above studies revealed that CCNPs exhibit improved delivery to and treatment of primary TNBC tumors compared to FZD7 NPs, further studies were performed to investigate the potential of CCNPs to target and treat TNBC bone metastasis. These experiments were performed under Animal Use Protocol (AUP) 1316 approved by the Institutional Animal Care and Use Committee of the University of Delaware. Female Balb/cJ mice, ∼6 weeks old, were purchased from Jackson Laboratory. Mice were fed a low chlorophyll diet and housed for at least 1 week prior to experiments. 4T1-Luc2 cells were prepared in sterile PBS at a concentration of 1.5 × 10^3^ cells per 20 μL and injected in the proximal tibiae using an x-ray guided syringe. Tumor formation was monitored by IVIS imaging every 2-3 days for 2 weeks. Mice with confirmed tumors were then divided into groups that received 100 µL saline, Cy5-labeled Bare NPs, or Cy5 CCNPs intravenously. After 8 h, the tibiae were excised and imaged *ex vivo* with the IVIS to visualize Cy5 signal, and the average signal in each tumor-bearing and non-tumor bearing bone was measured. The mean Cy5 radiant efficiency in each treatment group was normalized to the mean in the saline controls, then differences between groups were determined by ANOVA with post hoc Tukey.

### 2.18 CCNP Treatment Effect on TNBC Bone Metastases

To determine if the level of DOX delivered to TNBC lesions in bone by CCNPs was sufficient to slow disease progression, 4T1-Luc2 tumors were inoculated in the tibiae of 9 female, Balb/cJ mice aged ∼6 weeks as described above. Beginning 2 weeks post cell inoculation, 100 µL saline or DOX CCNPs were administered intravenously once weekly for 4 weeks at a DOX dose of 2 mg/kg. Tumor growth was monitored weekly by tracking luminescence using IVIS. The total flux in the area defined by the tumor signal was measured and the average total flux over time in each treatment group was plotted on a logarithmic base 10 scale.

### 2.19 Assessing Bone Structure in CCNP-Treated Mice Using Micro-Computed Tomography

MicroCT was used to evaluate bone integrity in mice during the study described in Section 2.18. For microCT analysis, animals were anesthetized with 2-3% isoflurane and positioned in a custom holder with the hind limbs fully extended. *In vivo* microCT scans were performed weekly using a Skyscan® 1276 scanner (Bruker). Imaging focused on the tibiae, with scanning parameters consistent with previously published protocols.^26, 27^ These included a 7 μm voxel size, 900 ms exposure time, and a 180° rotation with a 0.8° step size, resulting in a total scan time of approximately 4–5 minutes per mouse. Calibration phantoms were scanned alongside samples as density controls.

Following acquisition, scans were reconstructed using NRecon® software (Bruker). The left and right tibiae were then separated and individually realigned into a standardized orientation to enable consistent regional comparisons. This processing was performed using custom Python scripts previously described.^26, 27^ Regions of interest (ROIs) were defined using anatomical landmarks, including the proximal growth plate and distal tibiofibular junction (TFJ). Cortical bone was analyzed at multiple standardized regions: (i) proximal tibia near the tumor implantation site (40–90 slices distal to the proximal growth plate; ∼0.35 mm), (ii) midshaft cortical bone below the tumor site (450–500 slices proximal to the distal TFJ; ∼0.35 mm), and (iii) an extended proximal region spanning 300 slices distal to the proximal growth plate (∼2.1 mm). All ROIs were analyzed using a global threshold of 170–255 to isolate mineralized bone. Quantitative metrics included mean total cross-sectional bone area, polar moment of inertia, and bone volume. The differences between groups of these metrics were assessed using un-paired t-tests.

## 3. Results and Discussion

### 3.1 NP Synthesis & Physicochemical Characterization

DOX-loaded Bare NPs were synthesized and modified with TNBC cell membranes or FZD7 antibodies to produce CCNPs or FZD7 NPs, respectively **(Fig. 1A)**. Bare NPs had hydrodynamic diameter of 139.2 ± 5.0 nm and ζ-potential of −25.7 ± 2.3 mV (**Fig. 1B**). FZD7 NPs had a larger hydrodynamic diameter of 168.7 ± 6.9 nm and more neutral ζ-potential of −16.9 ± 3.7 mV. Extruded 4T1 cell membrane vesicles (4T1 MVs) had a diameter of 174.2 ± 3.9 nm and a ζ-potential of −31.3 ± 2.2 mV, while CCNPs had a diameter of 158.1 ± 6.8 nm and a ζ-potential of −30.6 ± 1.2 mV. The ∼20-30 nm size increase following antibody conjugation or membrane wrapping indicates surface modification. This is also evidenced by the shift in zeta potential for FZD7 NPs compared to Bare NPs, as well as the similar zeta potential between 4T1 MVs and 4T1 CCNPs. TEM demonstrated all NP formulations were spherical in morphology and relatively uniform in size, and CCNPs exhibited a core/shell structure with opaque 4T1 membranes surrounding the NP core **(Fig. 1C)**.

**Figure 1.**
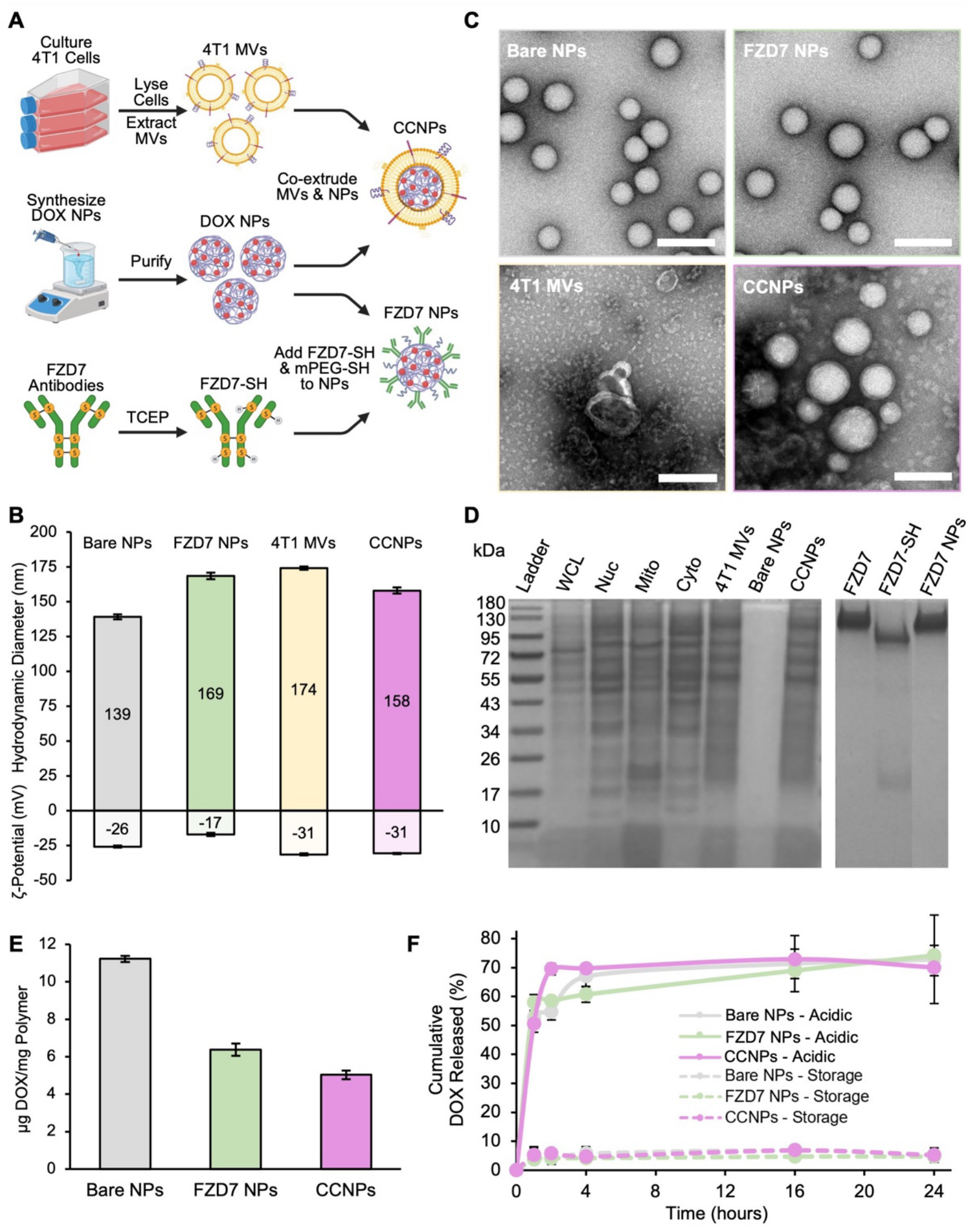
Characterization of NPs. (A) Scheme of the synthesis of FZD7 NPs and CCNPs. Created in BioRender. Kramarenko, G. (2026) https://BioRender.com/6do2ck2. (B) Hydrodynamic diameter and zeta potential of Bare NPs, FZD7 NPs, 4T1 MVs, and CCNPs. (n=9) (C) TEM images of each formulation. Scale = 200 nm. (D) (Left) SDS-PAGE showing proteins in whole cell lysate (WCL), nuclear (nuc), mitochondrial (mito), and cytosolic (cyto) fractions, 4T1 MVs, Bare NPs, and CCNPs. (Right) SDS-PAGE of unmodified FZD7 antibodies, TCEP-reduced FZD7 antibodies (FZD7-SH), and FZD7 NPs. Gel images have been cropped and lanes rearranged for display. Unmodified images are provided with the online raw data. (E) Quantification of DOX loading in Bare NPs, FZD7 NPs, and CCNPs. (n=9) (F) DOX release from each NP formulation under storage (pH 7.4, water, 4 °C) or acidic (pH 5.5, PBS, 37 °C) conditions. (n=3) Data in B, E, and F are mean ± standard error.

SDS-PAGE was used to compare the protein profiles of Bare NPs, whole cell lysate, 4T1 MVs, CCNPs, and the nuclear, mitochondrial, and cytosolic fractions of cells that were separated during membrane collection **(Fig. 1D)**. CCNPs share a nearly identical protein profile to that of MVs without major protein losses during wrapping. Additionally, CCNPs and 4T1 MVs have a reduced quantity of low molecular weight proteins that are seen in nuclear, mitochondrial, and cytosolic samples. SDS-PAGE was also used to characterize FZD7 antibodies, thiolated FZD7 antibodies (FZD7-SH), and FZD7 NPs (**Fig. 1D**). Samples of unmodified FZD7 antibodies and FZD7 NPs had similar molecular weights, while the molecular weight of FZD7-SH was slightly lower. Antibody loading on FZD7 NPs was measured by ELISA to be 51 ± 10 antibodies per NP. This corresponds to 870 antibodies per µm^2^ surface area with a conjugation efficiency of ∼14% compared to the number of antibodies added initially.

### 3.2 NP Drug Loading and Release Kinetics

Measurement of DOX loading (**Fig. 1E**) showed Bare NPs contained 11.2 ± 0.5 μg DOX/mg polymer, whereas FZD7 NPs and CCNPs had ∼50% lower loading at 6.4 ± 1.0 and 5.0 ± 0.7 μg DOX/mg polymer, respectively. The reduced DOX content in the modified NPs is attributed to the processing steps required for antibody conjugation and membrane wrapping. DOX release from each NP type was assessed under storage conditions (pH 7.4 water, 4 °C) and acidic conditions mimicking the environment of tumor cell lysosomes^28^ (pH 5.5 PBS, 37 °C with shaking) (**Fig. 1F**). Under storage conditions, DOX release over 24 h remained minimal at ∼5%, indicating stability of all NP formulations. In acidic conditions, a burst release of ∼50-60% was observed at 1 h, followed by gradual release, reaching ∼70% at 24 h for all groups. These findings of stability in storage combined with efficient DOX release in acidic conditions support the potential use of FZD7 NPs and CCNPs for tumor drug delivery.

### 3.3 TNBC Cell Uptake of CCNPs, FZD7 NPs, and Bare NPs

The interaction of Cy5-labeled NPs with 4T1 TNBC cells was determined by fluorescence imaging and flow cytometry **(Fig. 2A)**. Microscopy revealed a greater presence of CCNPs in the cytoplasm of 4T1 cells than FZD7 NPs, with both having elevated uptake compared to Bare NPs **(Fig. 2B)**. Flow cytometry data corroborate this result, as the mean Cy5 signal in CCNP-treated and FZD7 NP-treated cells was 2.36X and 2.07X higher, respectively, than the signal in cells treated with Bare NPs **(Fig. 2C)**. CCNP uptake was also significantly greater than FZD7 NP uptake. These data indicate that NP surface functionalization with FZD7 antibodies or TNBC plasma membranes significantly aides in TNBC cellular binding and uptake and that the multi-receptor targeting enabled by membranes appears superior to the single-receptor targeting enabled by antibodies.

**Figure 2.**
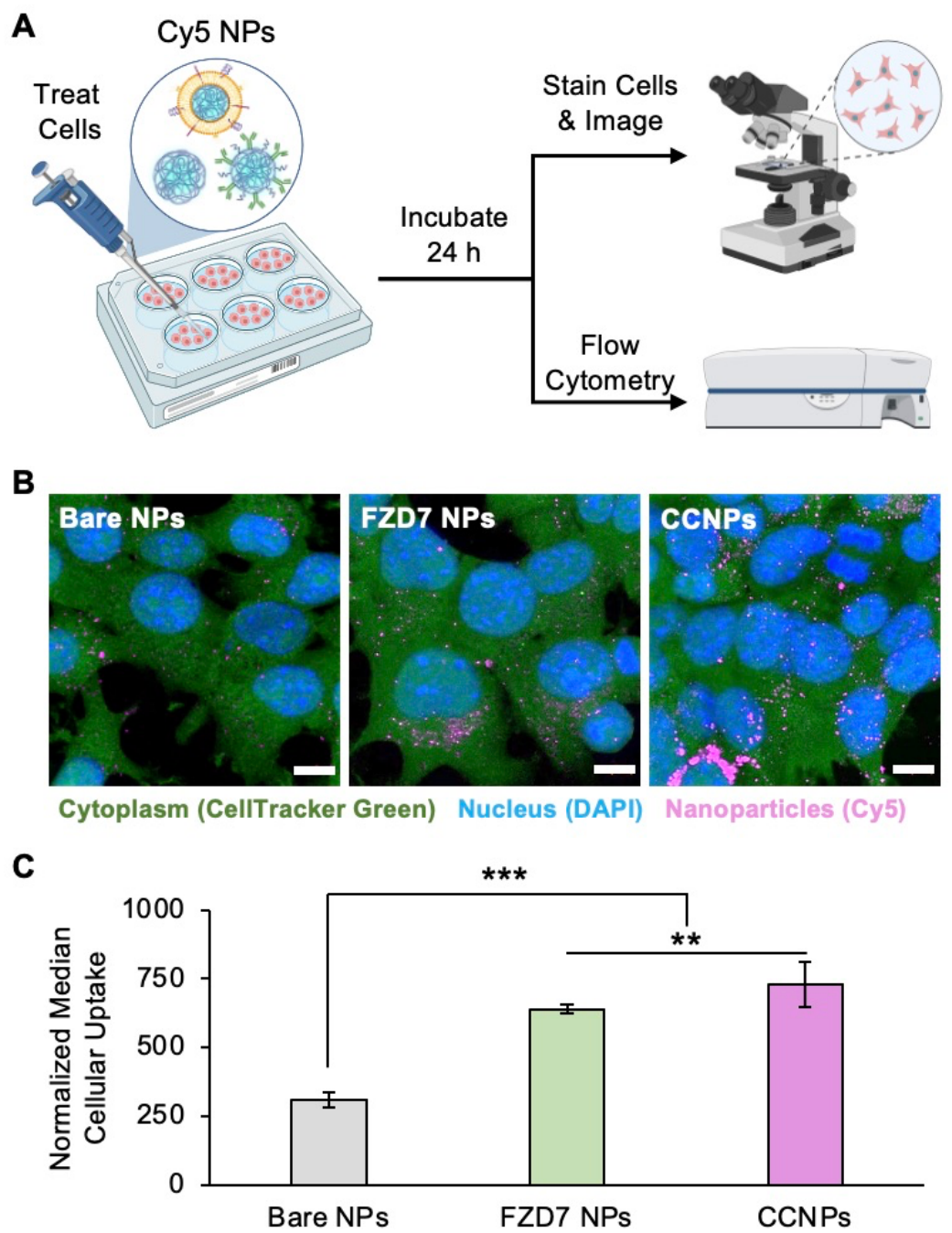
Evaluation of NP interactions with 4T1 cells. (A) Scheme of experimental workflow. Created in BioRender. Kramarenko, G (2026). https://BioRender.com/v3d881f. (B) Confocal microscopy images of Bare NPs, FZD7 NPs, or CCNPs in 4T1 cells. Scales = 10 µm. (C) Flow cytometry measurement of NP binding to/uptake by 4T1 cells, quantified as mean ± standard error of Cy5 MFI in each treatment group, normalized to untreated controls. (n=9) **p<0.01 and ***p<0.001 by ANOVA with post hoc Tukey.

### 3.4 Therapeutic Efficacy of DOX-Loaded NPs *In Vitro*

To determine whether the enhanced cellular uptake of CCNPs and FZD7 NPs compared to Bare NPs correlated with increased potency, we measured cellular metabolic activity in murine TNBC cells and DNA damage in human TNBC cells in response to treatment **(Fig. 3A)**. When 4T1 cells were treated with free DOX for 24 h at concentrations of 5, 10, or 20 µM, metabolic activity was reduced to 70%, 52%, and 45%, respectively, per alamarBlue assay **(Fig. S1A)**. At 10 µM DOX, Bare NPs reduced cell metabolic activity to ∼77%, whereas FZD7 NPs and CCNPs decreased metabolic activity to ∼65% and ∼52%, respectively **(Fig. 3B)**. CCNPs were significantly more effective than either FZD7 NPs or Bare NPs at the 95% confidence level. CCNPs were also the most effective treatment at a dose of 5 µM DOX (**Fig. S1B**), and at 20 µM both FZD7 NPs and CCNPs were significantly more effective than Bare NPs at reducing cellular metabolic activity (**Fig. S1C**).

**Figure 3.**
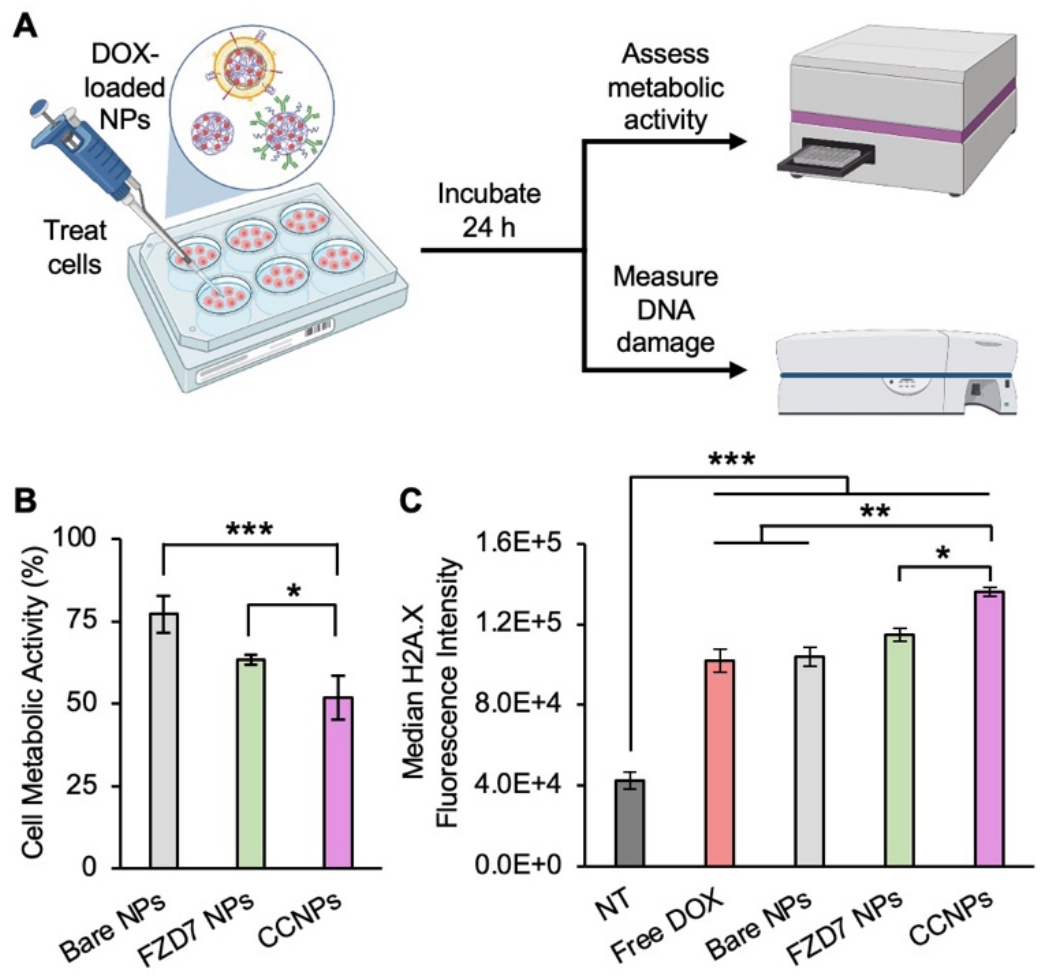
NP treatment effects on TNBC cells *in vitro*. (A) Depiction of experimental procedures to measure cellular response to treatment. Created in BioRender. Kramarenko, G. (2026) https://BioRender.com/fjcs6rt. (B) Quantification of 4T1 cell metabolic activity in response to treatment with DOX-loaded Bare NPs, FZD7 NPs, or CCNPs at a concentration of 10 µM DOX. Data are mean ± standard error. (n=9) (C) Flow cytometric analysis of DNA damage in MDA-MB-231 cells treated with 10 µM DOX either freely or encapsulated in NPs. For this study the FZD7 NPs targeted human FZD7 and the CCNPs were coated with MDA-MB-231 membranes. Data are mean ± standard error. (n=3) *p<0.05, **p<0.01, and ***p<0.001 by ANOVA with post hoc Tukey.

Since DOX induces DNA damage, we evaluated phosphorylation of H2A.X (Ser139) as an early marker of DNA damage in treated cells. Human MDA-MB-231 cells were used for this experiment and the CCNPs were made with MDA-MB-231-derived membranes. Flow cytometry revealed a highly significant increase in γH2A.X levels for all DOX-treated groups compared with untreated controls **(Fig. 3C)**. Free DOX and Bare NPs induced comparable levels of DNA damage, whereas FZD7 NPs produced ∼12% more DNA damage, although this increase was not statistically significant. CCNPs induced the most DNA damage, showing a significant increase compared to all other groups, with ∼18% more DNA breaks than FZD7 NPs and ∼31-33% more than Bare NPs or Free DOX **(Fig. 3C)**. These results from human TNBC cells mirror the trends in cellular uptake and metabolic activity observed in murine TNBC cells and affirm that NP surface modification enhances potency compared to Bare NPs, with CCNPs exerting the strongest effect.

### 3.5 Examination of NP Safety *In Vivo*

Biocompatibility of the platforms was assessed in healthy female Balb/cJ mice. The mice were treated once weekly for four weeks with saline, free DOX, or DOX-loaded Bare NPs, FZD7 NPs, or CCNPs (made with 4T1-derived membranes) at a dose of 2 mg/kg **(Fig. 4A)**. Mouse body weights were monitored throughout the duration of treatment as an indicator of systemic toxicity since chemotherapy drugs can result in weight loss. All mice maintained stable body weights **(Fig. 4B)**, indicating the therapies were well tolerated.

**Figure 4.**
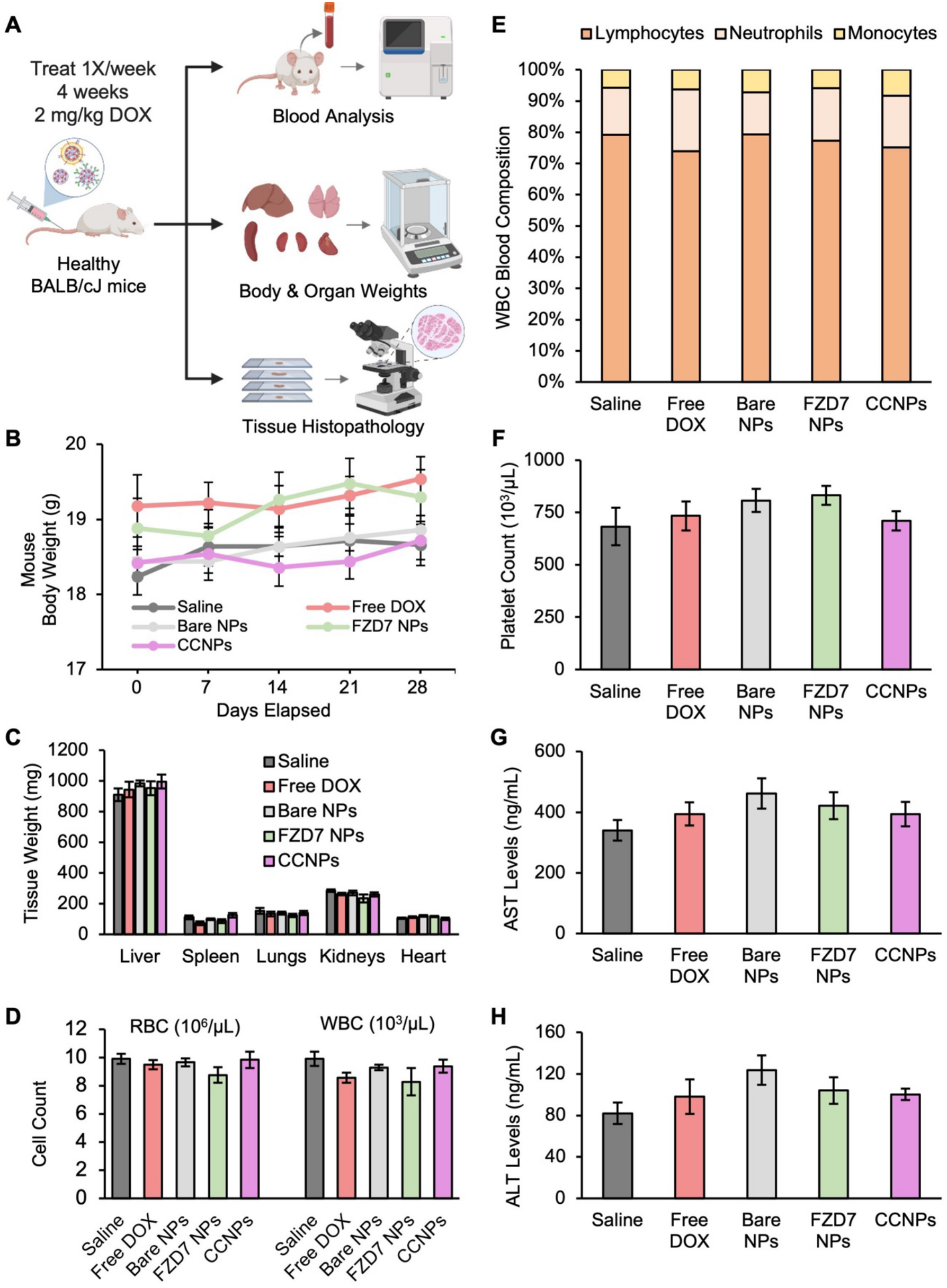
Biosafety analyses. (A) Experimental scheme. Created in BioRender. Kramarenko, G. (2026) https://BioRender.com/se58354. (B) Mean body weight of mice in each treatment group throughout the study. (C) Mean weight of tissues excised from mice at the study end. Blood collected at the end of the study was analyzed to report mean ± standard error in (D) counts of RBCs and WBCs, (E) composition of lymphocytes, monocytes, and neutrophils, (F) platelet counts, (G) mean AST levels, and (H) mean ALT levels in each treatment group. No significant differences between groups were identified by ANOVA for all metrics. (n=5)

At the study endpoint, the liver, spleen, lungs, kidneys, and heart were harvested to evaluate treatment-associated toxicity. Organ weights were unchanged relative to saline controls **(Fig. 4C)** and there were no detectable morphological abnormalities in any organ identified by histopathology **(Fig. S2)**. Despite the known cardiotoxicity associated with high-dose DOX, all treatment groups exhibited intact cardiac architecture with uniform, parallel cardiomyocyte bundles and clear striations, indicating no signs of cardiac damage.

Hematological analysis was also performed to assess potential DOX-induced blood toxicity **(Fig. 4D)**. RBC counts were comparable across all groups, while WBC counts showed a slight, non-significant decrease in DOX-treated mice relative to saline controls. Further analysis of WBC subpopulations revealed healthy proportions of lymphocytes, neutrophils, and monocytes with minimal variation among groups **(Fig. 4E)**, though free DOX caused more perturbation than other treatments. Platelet counts were also unchanged across all treatments, indicating no evidence of platelet cytotoxicity **(Fig. 4F)**. Because NPs are primarily cleared by the liver, serum AST and ALT levels were measured as indicators of hepatic toxicity **(Fig. 4G,H)**. All treatments modestly increased liver enzyme levels relative to saline controls, but the differences were not statistically significant. In aggregate, these results indicate the treatment regimens are well tolerated under the dosing conditions applied.

### 3.6 Analysis of NP Biodistribution in Tumor-Bearing Mice

The biodistribution and tumor accumulation of each NP type was evaluated in Balb/cJ mice with orthotopic 4T1 tumors **(Fig. 5A)**. When tumors reached an average volume of 100-200 mm^3^, saline or Cy5-labeled NPs were injected via the tail vein with equivalent MFI across all NP groups. After 24 h, tumors and major organs were excised for *ex vivo* IVIS imaging **(Fig. 5B)**.

**Figure 5.**
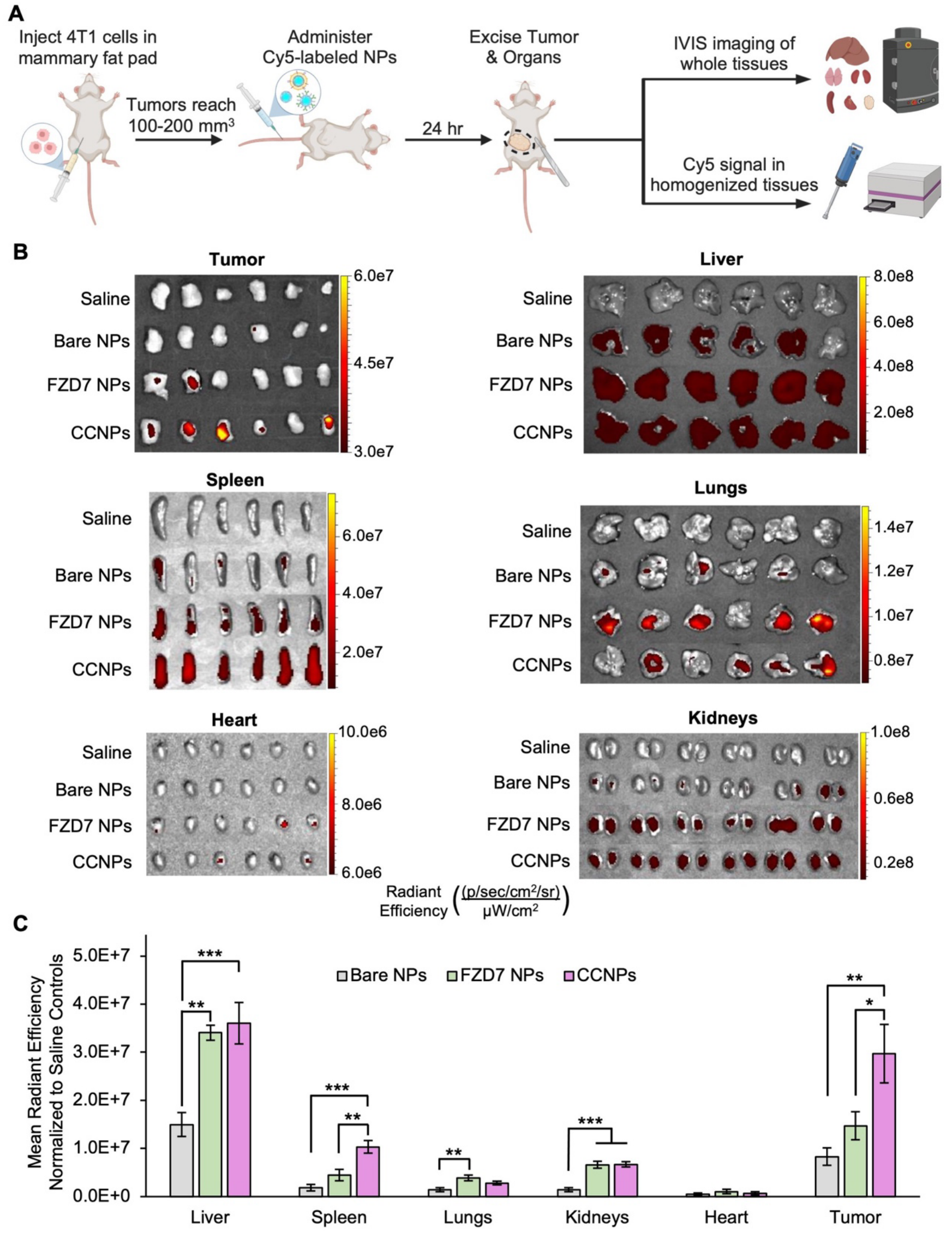
Analysis of NP biodistribution in mice with orthotopic 4T1 tumors. (A) Depiction of procedures. Created in BioRender. Kramarenko, G. (2026) https://BioRender.com/v9q8zwc. (B) IVIS images of Cy5 signal in whole tissues excised from mice 24 h post injection of saline, Bare NPs, FZD7 NPs, or CCNPs. (C) Quantification of mean IVIS radiant efficiency in each tissue after normalizing Cy5 signal in treatments to background in saline controls. (n=6 mice per group.) Error bars denote standard error. *p<0.05, **p<0.01, and ***p<0.001 by ANOVA with post hoc Tukey.

Average radiant efficiency was quantified in each tissue and autofluorescence in saline controls was subtracted from the signal in NP groups **(Fig. 5C)**. After imaging, excised tissues were weighed, homogenized, and Cy5 signal measured with a plate reader to quantify NP accumulation as fluorescence intensity normalized to tissue weight and saline controls **(Fig. S3A)**.

Both IVIS imaging and measurements of Cy5 signal in homogenized tissues revealed CCNPs had significantly enhanced tumor accumulation compared to FZD7 NPs and Bare NPs. By IVIS imaging, CCNPs had 2-fold greater and 3.6-fold greater tumor accumulation than FZD7 NPs and Bare NPs, respectively (**Fig. 5C)**, after subtracting background signal in saline controls, and by plate reader analysis CCNPs had 1.9-fold and 4.7-fold greater delivery than FZD7 NPs and Bare NPs, respectively (**Fig. S3A**). Cy5 signal in the liver, spleen, and kidneys of mice treated with CCNPs and FZD7 NPs was significantly greater than for mice treated with Bare NPs **(Fig. 5C, Fig. S3A)**; this elevated signal may be due to NPs remaining in circulation, as the mice were not perfused before organ collection. In the lungs, FZD7 NPs had the highest Cy5 signal, though the level of lung delivery was much less than to clearance organs (**Fig. 5C**). Minimal NP signal was observed in heart, with no significant differences among groups (**Fig. 5C**).

Cy5 signal in homogenized tissues closely matched trends from IVIS imaging (**Fig. S3A**). Data from homogenized tissues were used to determine the proportional distribution of NP signal across all excised tissues **(Fig. S3B**,**C)**. As expected, the majority of NP signal localized to the liver (80–90%), followed by the kidneys (4–7%) and spleen (4–6%), with minimal accumulation in lungs (0.5–1.5%) and heart (<0.5%). The level of liver delivery was reduced for CCNPs (∼80%) and FZD7 NPs (∼83%) compared to Bare NPs (∼89%), with the opposite trend observed in tumors. Tumor-associated NP signal accounted for 1.6% of the total signal for Bare NPs, 3.5% for FZD7 NPs, and 6.1% for CCNPs. These data affirm that NP surface modification enhances tumor targeting relative to unmodified NPs, with CCNPs exhibiting the highest tumor delivery. The superior tumor accumulation of CCNPs combined with their biosafety underscore their potential as a targeted TNBC therapy.

### 3.7 Comparing Efficacy of NP Formulations and Free DOX in in Mice with Orthotopic TNBC Tumors

Using the same orthotopic 4T1 tumor model, we evaluated the efficacy of the NP platforms and free DOX. Treatments were initiated when tumors reached 100–200 mm^3^, with tail vein injection performed once weekly for four weeks with saline, free DOX, or DOX-loaded Bare NPs, FZD7 NPs, or CCNPs at a DOX dose of 2 mg/kg **(Fig. 6A)**. Efficacy was assessed by longitudinal tumor caliper measurements (**Fig. 6B**), images of end-point tumor burden (**Fig. 6C**), and *ex vivo* histology measuring intratumoral proliferation and apoptosis **(Fig. 6D-F)**.

**Figure 6.**
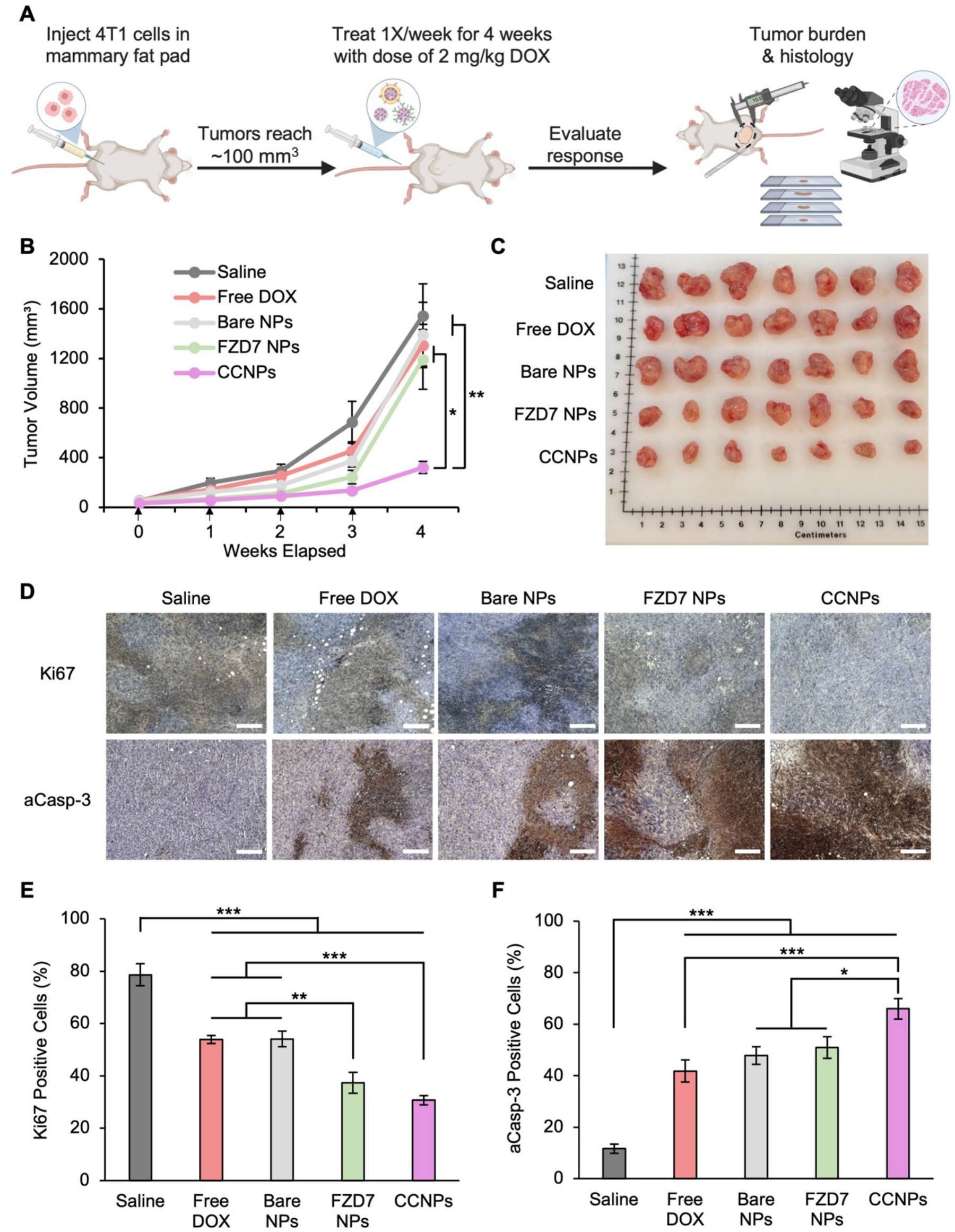
Treatment impact on orthotopic 4T1 tumors in Balb/cJ mice. (A) Depiction of experimental timeline. Created in BioRender. Kramarenko, G. (2026) https://BioRender.com/rbgiqkw. (B) Tumor volume (mean ± standard error) versus time in each group (n=7). Arrows indicate days of treatment injection. (C) Image of tumors excised from mice at the study end (one week after the final treatment injection). (D) Tumor sections from treated mice stained for Ki67 or aCasp-3 (brown) with hematoxylin counterstain (blue). Scale bars = 200 µm. (E) Quantification of Ki67 positive cells in tumor sections for each treatment group. Data are mean ± standard error. (n=7) (F) Quantification of aCasp-3 positive cells in tumor sections for each treatment group. Data are mean ± standard error. (n=7) *p<0.05, **p<0.01, and ***p<0.001 by ANOVA with post hoc Tukey.

Relative to controls, treatment with FZD7 NPs or CCNPs suppressed tumor growth, with CCNPs having a statistically significant effect on tumor volume **(Fig. 6B,C)**. Tumor growth followed an exponential trend, with a gradual, near-linear increase in volume observed during the first several weeks, followed by a pronounced exponential expansion. At the study end, saline-treated mice had an average tumor volume of 1,545 mm^3^, while free DOX and Bare NP-treated groups had modestly smaller tumor volumes of 1,307 mm^3^ and 1,391 mm^3^, respectively. Treatment with FZD7 NPs reduced average tumor volume to 1,192 mm^3^, corresponding to a 1.3-fold decrease relative to saline controls; however, this reduction was not statistically significant. In contrast, CCNPs produced a significant therapeutic benefit, reducing average tumor volume to 320 mm^3^, representing a 4.8-fold reduction relative to saline controls (**Fig. 6B**). Moreover, CCNPs reduced tumor volume by 3.7-fold compared to FZD7 NPs, a difference that was statistically significant and relatively consistent with the ∼2-fold increase in tumor accumulation observed in the biodistribution study. These results were confirmed visually, as tumors excised from CCNP-treated mice were notably smaller than those from other groups at the study end (**Fig. 6C**).

*Ex vivo* tumor weights showed trends consistent with the caliper measurements and images of tumor volume **(Fig. S4)**. Tumors from CCNP- and FZD7 NP-treated mice were significantly lighter than those from saline controls. The mean tumor weight in FZD7 NP-treated mice was ∼230 mg less than in mice treated with Free DOX or Bare NPs, but the difference was not statistically significant. CCNP treatment was significant compared to all other groups, decreasing tumor weight by approximately 3.6-fold versus Free DOX and Bare NPs and by 2.7-fold relative to FZD7 NPs. These findings indicate that enhanced tumor targeting by CCNPs directly translates into improved drug delivery and reduced tumor burden.

To assess treatment effect at the molecular level, tumor sections were stained for Ki67 to evaluate cellular proliferation and aCasp-3 to assess apoptosis **(Fig. 6D)**. Stained sections were quantitatively analyzed to determine the percentage of marker-positive cells **(Fig. 6E,F)**. Tumors from saline-treated mice had ∼79% Ki67-positive cells, and Free DOX and DOX-loaded Bare NPs significantly reduced Ki67 positivity to ∼54% (**Fig. 6E**). The modified NP groups had an even greater impact on proliferation, as tumors from FZD7 NP and CCNP groups had ∼37% and ∼31% Ki67-positive cells, respectively **(Fig. 6E)**. There was no significant difference in cell proliferation between FZD7 NP and CCNP treatment groups.

Staining for aCasp-3 revealed that all DOX-treated groups had significantly elevated apoptosis relative to saline controls **(Fig. 6D,F)**. Free DOX and Bare NPs produced ∼42% and ∼48% positive staining in tumors, respectively, corresponding to roughly a 4-fold increase compared with saline controls (**Fig. 6F**). FZD7 NPs induced ∼51% aCasp-3 positivity, comparable to Bare NPs, while CCNPs produced the highest apoptotic response at ∼66% positivity (**Fig. 6F**). CCNP-mediated apoptosis was significantly greater than that observed for all other treatment groups, indicating enhanced therapeutic activity.

Treatment impact on systemic disease burden was assessed by examining lungs and spleens (**Fig. 7**). Lungs were evaluated since 4T1 mammary fat pad tumors spontaneously metastasize to lungs **(Fig. 7A)**. H&E-stained lung sections were imaged (**Fig. 7A**) and the metastatic fraction of the lungs was quantified (**Fig. 7B)**. This analysis considers both distinct nodules and highly nucleated regions of the lungs to be positive for metastasis. Modified NP groups yielded the lowest metastatic burden by this analysis, with lungs of mice treated with FZD7 NPs and CCNPs exhibiting average metastatic fractions of ∼21% and ∼14%, respectively, compared with ∼38% in saline controls and 30-33% in Free DOX and Bare NP groups **(Fig. 7B)**. This result was corroborated by measurement of *ex vivo* lung weights (**Fig. 7C**), where both CCNP- and FZD7 NP-treated mice had significantly lower lung weights compared with saline controls, indicating reduced disease burden.

**Figure 7.**
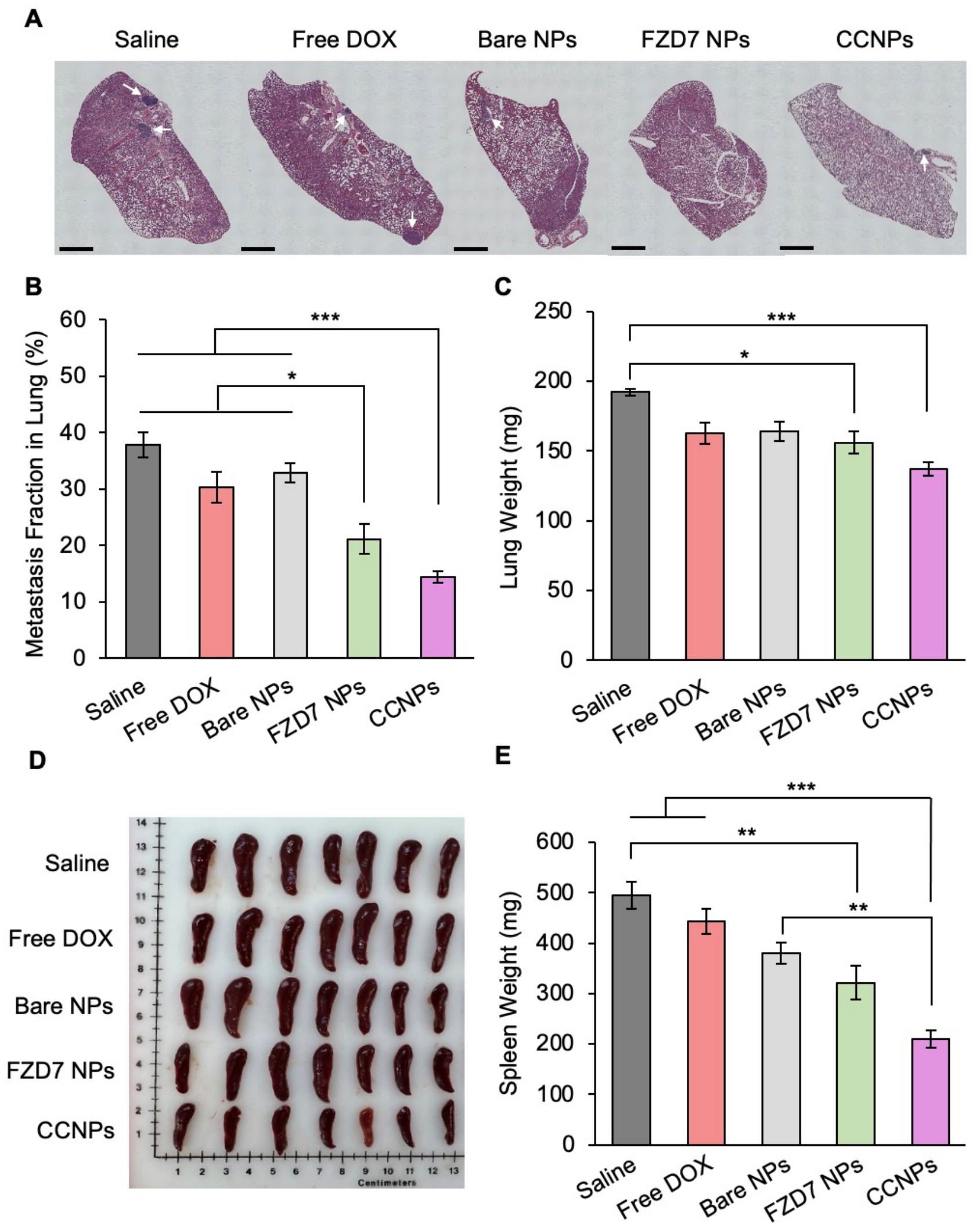
Treatment impact on systemic disease burden. (A) H&E-stained sections of lungs in each treatment group. Arrows denote representative metastatic nodules. Notable differences in nuclear density (indicative of metastatic burden) were observed between groups. Scale bars = 2500 µm. (B) Quantification of the mean ± standard error in metastatic area of the lungs in each treatment group. (C) Mean ± standard error in lung weight for each treatment group. (D) Images of spleens excised from mice at the end of treatment. (E) Mean ± standard error in spleen weight in each treatment group. (n=7 for B, C, and E.) *p<0.05, **p<0.01, and ***p<0.001 by ANOVA with post hoc Tukey.

Impact on metastatic progression was further supported by differences in spleen size between groups (**Fig. 7D,E)**. Spleen was studied since splenomegaly is indicative of metastatic progression in the 4T1 mammary fat pad tumor model.^29^ Mice treated with CCNPs or FZD7 NPs had visually smaller spleens compared with other groups (**Fig. 7D**), with weights approximately 2.4-fold and 1.5-fold lower, respectively, than saline controls (**Fig. 7E**). These findings, combined with those from lungs, support that CCNPs and FZD7 NPs can reduce TNBC metastatic progression, with CCNPs having the greatest effect.

Collectively, these data demonstrate surface-modified NPs significantly improve therapeutic outcomes compared with unmodified NPs and free drug controls. Among the formulations tested, CCNPs consistently yielded the greatest reduction in primary tumor growth and metastatic burden, likely due to their improved tumor accumulation enabled through multi-receptor binding interactions.

### 3.8 CCNP Targeting and Treatment of TNBC Lesions in Bone

The head-to-head comparison studies in mice with orthotopic 4T1 tumors demonstrated that CCNPs exhibit superior tumor targeting and therapeutic efficacy compared to FZD7 NPs and Bare NPs. Given these findings, we examined whether CCNPs could target metastatic TNBC lesions at anatomically challenging sites, such as bone. Osteolytic bone lesions are a common complication of metastatic breast cancer and are associated with severe skeletal-related events that are difficult to treat and can be fatal.^30, 31^ Moreover, skeletal integrity is progressively compromised in postmenopausal women and further deteriorates after breast cancer diagnosis, underscoring the clinical need for improved therapies for bone-resident tumors.^32^ Accordingly, we tested CCNPs’ ability to accumulate in tumor-bearing bone and reduce tumor burden **(Fig. 8A)**.

**Figure 8.**
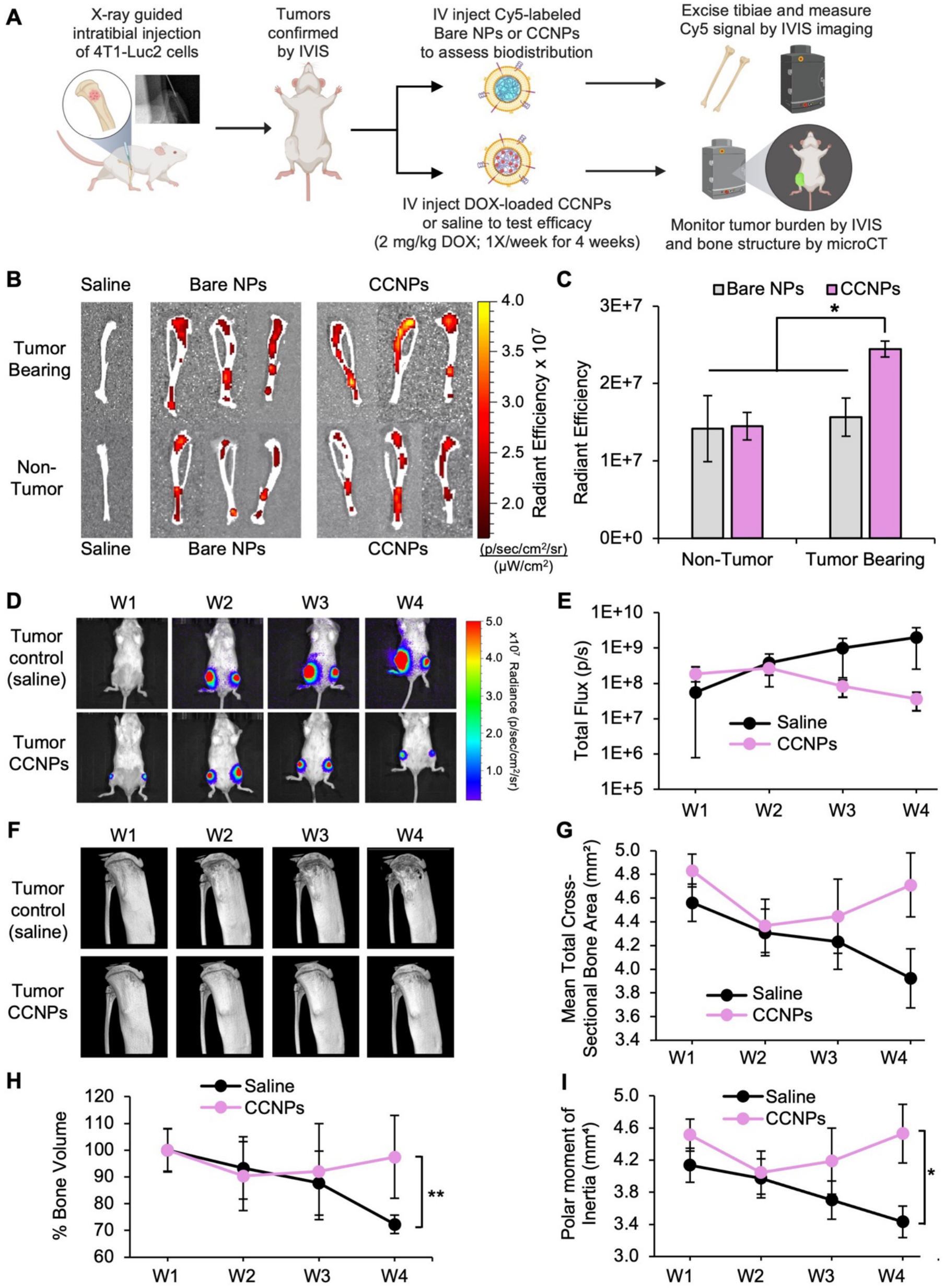
Evaluation of CCNP treatment of TNBC lesions in bone. (A) Scheme of biodistribution and efficacy studies. Created in BioRender. Kramarenko, G. (2026) https://BioRender.com/8isa2z5. (B) IVIS images of excised tibiae showing Cy5 signal from Bare NPs and CCNPs in tumor-bearing or non-tumor bearing bones. (C) Quantification of Cy5 signal in tibiae from IVIS data. (n=3) (D) IVIS images of tumor growth in bone versus time in mice treated with saline or DOX-loaded CCNPs. (E) Tumor flux versus time in each treatment group. (n=7 saline, n=8 CCNPs) (F) Longitudinal microCT images of tibia from representative mice showing the level of bone destruction near the tumor injection site. MicroCT images were used to quantify (G) total cross-sectional bone area, (H) bone volume, and (I) polar moment of inertia versus time in each study group. (n=6-7 per group) All graphs show mean ± standard error. *p<0.05 and **p<0.01 by ANOVA with post hoc Tukey (C) or unpaired t-tests (E, G, H, and I).

To assess targeting of TNBC lesions in bone, 4T1-luc2 cells were injected into the proximal tibiae of Balb/cJ mice and Cy5-labeled CCNPs, Bare NPs, or saline were administered intravenously after tumor formation was confirmed by IVIS imaging. At 8 h post NP injection, tibiae were excised and imaged via IVIS to evaluate NP accumulation based on Cy5 signal **(Fig. 8B)**. Data were quantified as Cy5 radiant efficiency in the entire bone normalized to saline controls (**Fig. 8C**). Both Bare NPs and CCNPs exhibited detectable signal in tumor-bearing and non-tumor-bearing bones. There was comparable accumulation of each NP in non-tumor-bearing bones, but CCNPs exhibited significantly greater accumulation in tumor-bearing bones, with ∼56% higher signal compared to Bare NPs **(Fig. 8C)**. The preferential accumulation of CCNPs in tumor-bearing bone supports their potential utility for treating metastatic TNBC in skeletal sites.

Since CCNPs could accumulate in TNBC lesions in bone, we next assessed their ability to reduce tumor burden. Tumors were inoculated in both tibiae (though tumor acceptance was <100%), and once tumors were established the mice were treated with saline (n=5 mice, 7 tumors) or DOX-loaded CCNPs (n=4 mice, 8 tumors), administered intravenously once weekly for four weeks at a DOX dose of 2 mg/kg. Tumor progression was monitored weekly by IVIS imaging **(Fig. 8D)**, and the average total flux of the luminescent signal over the treatment period was quantified **(Fig. 8E)**. Mice in the saline control group exhibited a progressive increase in tumor burden over time. In contrast, mice treated with DOX-loaded CCNPs showed a marked reduction in tumor-associated luminescence after two weeks of treatment, with continued decreases observed following subsequent dosing (**Fig. 8E**). At the study end, there was an approximately 55-fold reduction in tumor total flux in mice treated with DOX-loaded CCNPs compared to controls. This indicates the level of DOX delivered to TNBC lesions in bone by CCNPs is sufficient to reduce disease burden.

In addition to quantifying DOX-CCNPs’ impact on tumor burden, we also measured impact on bone integrity by microCT analysis. Tumor-bearing tibiae were imaged weekly throughout treatment. Reconstructed images revealed that CCNP-treated mice had better preservation of normal bone architecture, whereas untreated tumor controls exhibited pronounced osteolytic lesions and structural deterioration **(Fig. 8F)**. To quantitatively evaluate tumor-associated bone degradation, we measured the mean cortical cross-sectional bone area at defined ROIs corresponding to the proximal tibia (tumor site) and the midshaft, based on anatomical landmarks including the proximal growth plate and distal tibia-fibular junction **(Fig. 8G)**. Tumor control mice exhibited a progressive decrease in cross-sectional bone area over time, indicative of sustained bone loss. In contrast, CCNP-treated mice showed a slight initial reduction, followed by recovery toward baseline levels with continued treatment. This demonstrates CCNP treatment mitigates tumor-induced bone loss and preserves cortical bone structure.

We next quantified changes in cortical bone volume within the tumor-bearing region, normalized to baseline values following tumor inoculation **(Fig. 8H)**. Consistent with cross-sectional area measurements, CCNP-treated mice-maintained bone volume throughout the study, whereas tumor controls exhibited a continuous decline. By the study endpoint, CCNP-treated bones showed minimal loss (∼3%), while tumor controls demonstrated a significant substantial reduction (∼28%). These findings further support CCNPs’ ability to limit osteolytic progression and preserve bone mass.

Finally, we assessed the cortical polar moment of inertia (PMOI) at the proximal tibia and midshaft to evaluate changes in bone geometry and mechanical competence **(Fig. 8I)**. PMOI reflects the distribution of bone material about the central axis and is directly related to resistance to expansion and torsional forces.^26, 33, 34^ In control mice, PMOI progressively decreased, indicating compromised structural integrity and increased susceptibility to mechanical failure due to tumor-induced cortical disruption. In contrast, CCNP-treated mice exhibited only a minor initial decrease, followed by recovery to near-baseline levels with continued treatment. This stabilization of PMOI suggests that CCNP treatment preserves not only bone mass but also the spatial distribution of cortical material necessary for maintaining mechanical strength.

Collectively, these findings signify that DOX-loaded CCNPs can inhibit tumor-driven osteolysis, preserving structural and functional bone integrity in the presence of metastatic lesions.

## 4. Conclusions

This work systematically evaluated NP surface engineering strategies to enhance drug delivery to TNBC primary tumors and metastatic lesions. Direct comparison of unmodified NPs, antibody-conjugated NPs, and membrane-wrapped NPs revealed that membrane functionalization confers clear advantages in cellular uptake, tumor accumulation, and therapeutic efficacy. *In vitro*, CCNPs enhanced intracellular delivery of DOX, resulting in increased DNA damage and reduced cell viability relative to both Bare NPs and FZD7 NPs, highlighting the importance of NP surface chemistry in modulating biological interactions.

In orthotopic TNBC tumor models, CCNPs exhibited increased tumor accumulation and superior therapeutic outcomes, with marked reductions in tumor growth compared to all other groups. These findings correlated closely with biodistribution analyses, indicating that enhanced tumor localization is a key driver of the observed therapeutic benefit. Notably, the CCNPs consistently outperformed FZD7 NPs, suggesting that the multiple protein/receptor interactions enabled by membrane coatings are more effective for tumor targeting than the single ligand/receptor interactions enabled by antibody coatings. Beyond improved ligand/receptor interactions, other factors may contribute to the enhanced performance of biomimetic NPs, including protein corona composition, ligand density, and more.^11, 35^ These factors may be investigated in future research to determine the mechanistic underpinning for the improved performance of membrane-cloaked NPs compared to antibody-coated NPs.

Importantly, DOX-loaded CCNPs were also effective in a clinically relevant bone metastasis model, where pilot studies showed that CCNPs had enhanced accumulation in tumor-bearing bone compared to uncoated NPs and substantially reduced tumor burden compared to untreated controls. These results indicate that CCNPs are capable of accessing and delivering therapeutic payloads to complex metastatic microenvironments while preserving bone structure and morphology, which is exciting given the challenges associated with treating osteolytic metastases.

Collectively, this work establishes membrane-wrapped NPs as a robust drug delivery platform capable of improving both primary tumor and metastatic disease outcomes in subjects with TNBC. Future studies are needed to evaluate long-term safety and therapeutic durability, and to assess efficacy in additional metastatic models, such as lung and brain metastases. Future work could also explore derivatives of this platform that incorporate alternative therapeutic payloads or encapsulate anti-tumor agents along with anabolic agents to provide a wholistic approach to combatting cancer-induced osteolysis. These efforts would help define the translational potential of CCNP-based therapies for managing metastatic TNBC and other forms of cancer.

In addition to demonstrating the benefits of DOX-loaded CCNPs for treatment of TNBC, this work advances understanding of how NP surface engineering impacts biological interactions and functional performance. These studies established that CCNPs are more effective than FZD7 NPs for targeting and treating TNBC. Future investigations should affirm this result by comparing CCNPs against NPs coated with other tumor-targeting antibodies and expand the studies to cancers and membrane sources beyond TNBC. Such head-to-head comparisons will reveal key structure/function relationships to guide the rational design of improved anti-cancer nanomedicines.

## Supporting information

Raw Data

## 5. Author contributions

Conceptualization—E.S.D., G.C.K., L.W.; Funding acquisition— E.S.D., L.W.; Methodology—E.S.D., G.C.K., L.W., R.M.G.; Investigation—G.C.K., C.R-C., R.M.G., K.L., E.H.S., N.D.D., M.A.S., E.C.H., S.P.T., A.D.S; Supervision and project administration— E.S.D., L.W.; Resources—K.L.; Data curation and formal analysis—G.C.K., R.M.G.; Visualization—G.C.K., R.M.G., E.S.D.; Writing—original draft—G.C.K, R.M.G.; Writing—review & editing—G.C.K., R.M.G., E.S.D., L.W.

## 7. Data availability

The data supporting this articles have been included as part of the Supplementary Information.

## 8. Acknowledgements

The authors thank the staff in the Delaware Biotechnology Institute (DBI) and the Delaware Center for Musculoskeletal Research Center of Biomedical Research Excellence (DCMR COBRE) for their technical support. This work was supported by the National Institutes of Health under award numbers R35GM149292, R01CA211925, and 3P20-GM103653-10S2. G.C.K. and A.D.S. received support from the graduate traineeship program NRT-HDR: Computing and Data Science Training for Materials Innovation, Discovery, and AnalysticS (MIDAS) funded by National Science Foundation grant 2125703. E.H.S. received support from the National Science Foundation Graduate Research Fellowship Program under award number 1940700. N.D.D. received support from the University of Delaware Summer Scholars Program. Equipment access was supported by NIH P20GM139760. Microscopy access was supported by grants from the NIH-NIGMS (P20 GM103446, P20GM139760) and the State of Delaware. Confocal microscopy equipment was acquired with support from NIH-NIGMS (S10 OD016361, P20GM103446, and P20GM113125). Transmission electron microscopy equipment was acquired with the Unidel Foundation.

