## Supporting Information for "Comparison of antibody-targeted and cancer cell membrane-coated nanoparticles for doxorubicin delivery to triple-negative breast cancer"

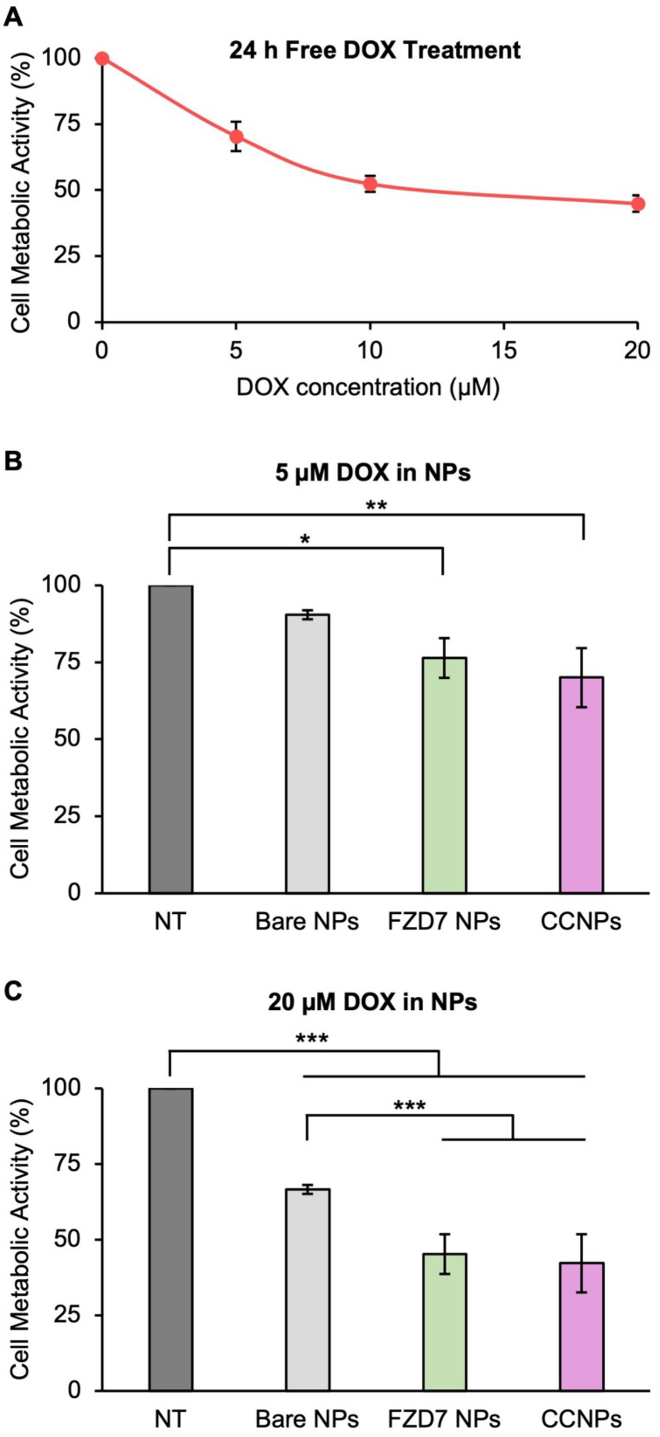


**Figure S1.** Metabolic activity of 4T1 cells in response to treatment with (A) free DOX across a range of concentrations spanning 0 to 20 µM or with (B, C) Dox-loaded Bare NPs, FZD7 NPs, or CCNPs at a DOX concentration of 5 µM (B) or 20 µM (C). Data show mean ± standard error. *$p<0.05$, **$p<0.01$, and ***$p<0.001$ by ANOVA with post hoc Tukey.

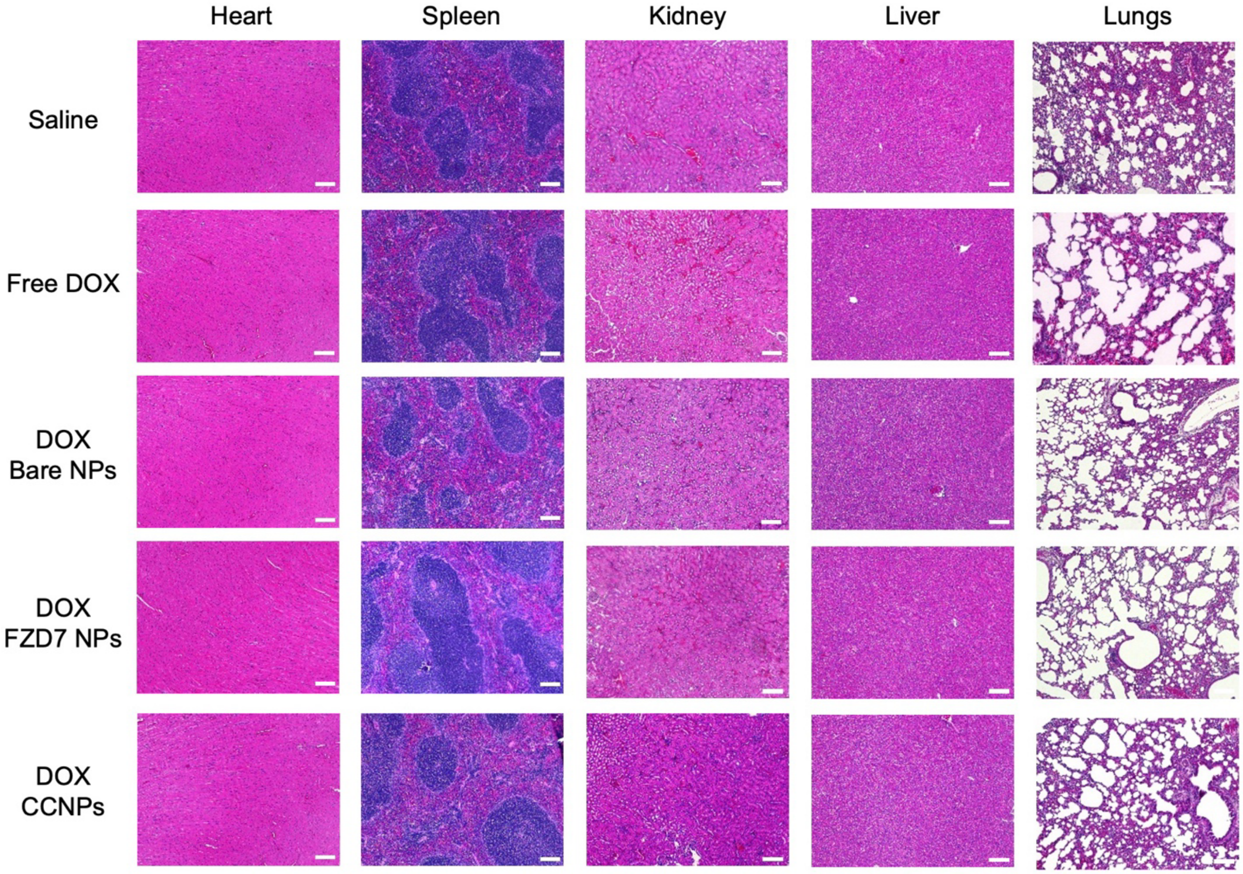


**Figure S2.** H&E-stained sections of heart, spleen, kidney, liver, and lungs from representative mice in each treatment group. Scale bars = 100 μm.

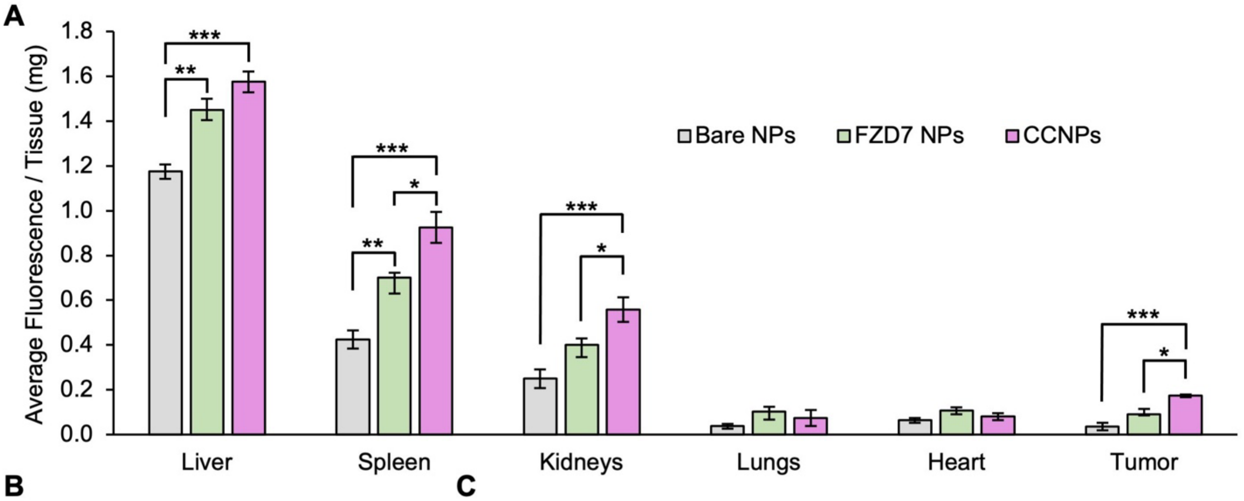


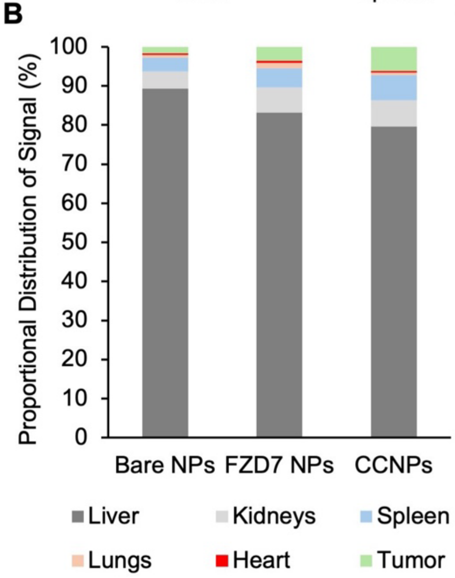


**C**

| | Liver | Kidneys | Spleen | Lungs | Heart | Tumor |
|---|---|---|---|---|---|---|
| Bare NPs | 89.4 | 4.3 | 3.6 | 0.6 | 0.5 | 1.6 |
| FZD7 NPs | 83.3 | 6.3 | 5.0 | 1.4 | 0.5 | 3.5 |
| CCNPs | 79.7 | 6.7 | 6.4 | 0.7 | 0.4 | 6.1 |

**Figure S3.** Analysis of NP biodistribution based on measurement of Cy5 signal in homogenized tissues. (A) Average fluorescence per milligram of tissue. Data show mean ± standard error. *$p<0.05$, **$p<0.01$, and ***$p<0.001$ by ANOVA with post hoc Tukey. (B,C) Proportional distribution of Bare NPs, FZD7 NPs, and CCNPs to different organs based on the relative signal in each tissue.

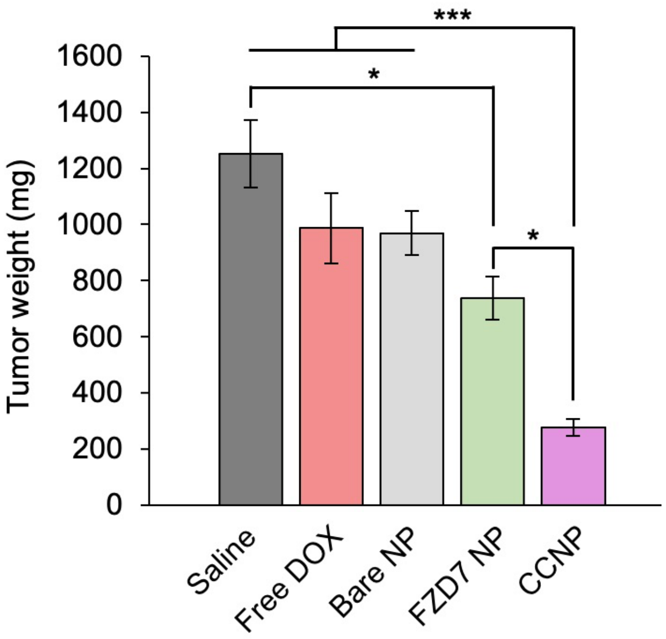


**Figure S4.** Weight of tumors excised from mice treated with saline, free DOX, or DOX-loaded Bare NPs, FZD7 NPs, or CCNPs at the end of the study period. Data show mean ± standard error. *$p<0.05$, and ***$p<0.001$ by ANOVA with post hoc Tukey.
