## Supplementary material for "Comparison of antibody-targeted and cancer cell membrane-coated nanoparticles for doxorubicin delivery to triple-negative breast cancer": Raw Data

| **Diameter (nm)** | Replicate 1 | Replicate 2 | Replicate 3 | Replicate 4 | Replicate 5 | Replicate 6 | Replicate 7 | Replicate 8 | Replicate 9 |
| --- | --- | --- | --- | --- | --- | --- | --- | --- | --- |
| Bare NPs | 132 | 134 | 137 | 145 | 148 | 141 | 138 | 138 | 140 |
| FZD7 NPs | 167 | 170 | 162 | 155 | 175 | 173 | 178 | 168 | 170 |
| 4T1 Membranes | 178 | 175 | 176 | 168 | 175 | 180 | 169 | 175 | 172 |
| CCNPs | 155 | 160 | 158 | 171 | 165 | 152 | 148 | 156 | 158 |

| **Zeta Potential (mV)** | Replicate 1 | Replicate 2 | Replicate 3 | Replicate 4 | Replicate 5 | Replicate 6 | Replicate 7 | Replicate 8 | Replicate 9 |
| --- | --- | --- | --- | --- | --- | --- | --- | --- | --- |
| Bare NPs | -30 | -26 | -25 | -26 | -25 | -25 | -28 | -22 | -24 |
| FZD7 NPs | -15 | -20 | -18 | -22 | -14 | -10 | -15 | -18 | -20 |
| 4T1 Membranes | -35 | -32 | -34 | -30 | -32 | -30 | -31 | -28 | -30 |
| CCNPs | -30 | -32 | -31 | -29 | -32 | -30 | -32 | -30 | -29 |

| **DOX Loading (µg DOX/mg Polymer)** | Replicate 1 | Replicate 2 | Replicate 3 | Replicate 4 | Replicate 5 | Replicate 6 | Replicate 7 | Replicate 8 | Replicate 9 |
| --- | --- | --- | --- | --- | --- | --- | --- | --- | --- |
| Bare NPs | 11.65 | 12.07 | 11.23 | 10.78 | 11.69 | 10.99 | 10.56 | 10.85 | 11.25 |
| FZD7 NPs | 6.48 | 6.79 | 6.02 | 4.84 | 5.26 | 5.66 | 7.76 | 7.5 | 7.03 |
| CCNPs | 5.72 | 6.02 | 5.65 | 4.86 | 3.99 | 4.2 | 5.23 | 4.75 | 4.86 |

| **DOX Release %** | Replicate 1 | Replicate 2 | Replicate 3 |
| --- | --- | --- | --- |
| Bare NPs - Storage 0hr | 0.0 | 0.0 | 0.0 |
| Bare NPs - Storage 1hr | 2.0 | 3.6 | 10.1 |
| Bare NPs - Storage 2hr | 2.0 | 2.0 | 8.5 |
| Bare NPs - Storage 4hr | 10.1 | 2.0 | 5.2 |
| Bare NPs - Storage 16hr | 6.9 | 8.5 | 5.2 |
| Bare NPs - Storage 24hr | 10.1 | 3.6 | 2.0 |
| | Replicate 1 | Replicate 2 | Replicate 3 |
| FZD7 NPs - Storage 0hr | 0.0 | 0.0 | 0.0 |
| FZD7 NPs - Storage 1hr | 5.2 | 2.0 | 3.6 |
| FZD7 NPs - Storage 2hr | 5.2 | 2.0 | 5.2 |
| FZD7 NPs - Storage 4hr | 5.2 | 3.6 | 3.6 |
| FZD7 NPs - Storage 16hr | 5.2 | 3.6 | 5.2 |
| FZD7 NPs - Storage 24hr | 5.2 | 3.6 | 5.2 |
| | Replicate 1 | Replicate 2 | Replicate 3 |
| CCNPs - Storage 0hr | 0.0 | 0.0 | 0.0 |
| CCNPs - Storage 1hr | 0.3 | 5.2 | 10.1 |
| CCNPs - Storage 2hr | 3.6 | 5.2 | 8.5 |
| CCNPs - Storage 4hr | 3.6 | 5.2 | 5.2 |
| CCNPs - Storage 16hr | 3.6 | 8.5 | 8.5 |
| CCNPs - Storage 24hr | 5.2 | 6.9 | 3.6 |
| | Replicate 1 | Replicate 2 | Replicate 3 |
| Bare NPs - Acidic 0hr | 0.0 | 0.0 | 0.0 |
| Bare NPs - Acidic 1hr | 50.2 | 57.6 | 50.3 |
| Bare NPs - Acidic 2hr | 51.3 | 58.7 | 54.2 |
| Bare NPs - Acidic 4hr | 60.7 | 68.2 | 72.0 |
| Bare NPs - Acidic 16hr | 74.2 | 70.0 | 70.1 |
| Bare NPs - Acidic 24hr | 72.9 | 74.5 | 71.0 |
| | Replicate 1 | Replicate 2 | Replicate 3 |
| FZD7 NPs - Acidic 0hr | 0.0 | 0.0 | 0.0 |
| FZD7 NPs - Acidic 1hr | 53.2 | 53.0 | 67.5 |
| FZD7 NPs - Acidic 2hr | 58.0 | 56.1 | 61.2 |
| FZD7 NPs - Acidic 4hr | 52.2 | 61.9 | 68.0 |
| FZD7 NPs - Acidic 16hr | 61.8 | 67.2 | 77.9 |
| FZD7 NPs - Acidic 24hr | 65.2 | 71.8 | 85.6 |
| | Replicate 1 | Replicate 2 | Replicate 3 |
| CCNPs - Acidic 0hr | 0.0 | 0.0 | 0.0 |
| CCNPs - Acidic 1hr | 59.7 | 48.8 | 43.0 |
| CCNPs - Acidic 2hr | 63.6 | 69.5 | 75.4 |
| CCNPs - Acidic 4hr | 67.0 | 72.2 | 70.0 |
| CCNPs - Acidic 16hr | 75.8 | 60.9 | 81.9 |
| CCNPs - Acidic 24hr | 71.6 | 61.0 | 77.5 |

| **Cell Uptake (Fluorescence)** | Replicate 1 | Replicate 2 | Replicate 3 | Replicate 4 | Replicate 5 | Replicate 6 | Replicate 7 | Replicate 8 | Replicate 9 |
|---|---|---|---|---|---|---|---|---|---|
| NT | 346 | 395 | 382 | 354 | 365 | 365 | 362 | 384 | 374 |
| Bare NPs | 101,123 | 99,523 | 95,413 | 110,146 | 115,301 | 125,150 | 118,532 | 131,127 | 140,146 |
| FZD7 NPs | 253,505 | 263,640 | 255,974 | 225,640 | 232,024 | 233,694 | 220,154 | 231,102 | 230,015 |
| CCNPs | 265,685 | 258,606 | 256,064 | 285,097 | 306,558 | 310,548 | 255,200 | 255,697 | 256,485 |

| **Cell Metabolic Activity (Fluorescence)** | Replicate 1 | Replicate 2 | Replicate 3 | Replicate 4 | Replicate 5 | Replicate 6 | Replicate 7 | Replicate 8 | Replicate 9 |
| --- | --- | --- | --- | --- | --- | --- | --- | --- | --- |
| NT | 13,950 | 14,624 | 14,700 | 12,632 | 12,403 | 12,525 | 13,930 | 14,840 | 15,290 |
| Bare NPs | 10,016 | 10,210 | 11,987 | 11,565 | 10,316 | 10,338 | 10,753 | 11,150 | 10,022 |
| FZD7 NPs | 10,565 | 10,970 | 10,086 | 11,400 | 7,095 | 7,360 | 7,289 | 7,442 | 8,728 |
| CCNPs | 8,701 | 9,001 | 9,844 | 6,085 | 5,496 | 5,007 | 6,504 | 6,310 | 7,904 |

| **H2A.X (Fluorescence)** | Replicate 1 | Replicate 2 | Replicate 3 |
| --- | --- | --- | --- |
| NT | 47,481 | 34,493 | 45,838 |
| Free DOX | 102,013 | 92,195 | 111,924 |
| Bare NPs | 100,940 | 97,697 | 113,020 |
| FZD7 NPs | 120,032 | 115,012 | 109,359 |
| CCNPs | 132,795 | 134,817 | 140,079 |

| **Cell Metabolic Activity Free DOX (Fluorescence)** | Replicate 1 | Replicate 2 | Replicate 3 | Replicate 4 | Replicate 5 | Replicate 6 |
| --- | --- | --- | --- | --- | --- | --- |
| NT | 40,148 | 37,490 | 38,149 | 39,079 | 37,336 | 42,608 |
| 5 uM | 31,768 | 32,158 | 31,472 | 21,986 | 23,563 | 23,738 |
| 10 uM | 20,961 | 21,727 | 23,344 | 15,643 | 19,518 | 21,503 |
| 20 uM | 13,339 | 19,851 | 14,495 | 18,075 | 18,778 | 20,650 |

| **Cell Metabolic Activity 5uM DOX (Fluorescence)** | Replicate 1 | Replicate 2 | Replicate 3 | Replicate 4 | Replicate 5 | Replicate 6 | Replicate 7 | Replicate 8 | Replicate 9 |
| --- | --- | --- | --- | --- | --- | --- | --- | --- | --- |
| NT | 12,366 | 12,409 | 12,378 | 15,290 | 12,624 | 12,701 | 13,009 | 12,628 | 13,364 |
| Bare NPs | 11,025 | 11,496 | 12,431 | 11,495 | 12,454 | 12,395 | 11,490 | 11,895 | 10,985 |
| FZD7 NPs | 11,786 | 10,754 | 11,785 | 11,697 | 6,720 | 6,356 | 11,543 | 11,796 | 6,708 |
| CCNPs | 14,206 | 13,954 | 13,424 | 5,082 | 6,234 | 6,788 | 7,254 | 5,773 | 9,090 |

| **Cell Metabolic Activity 20uM DOX (Fluorescence)** | Replicate 1 | Replicate 2 | Replicate 3 | Replicate 4 | Replicate 5 | Replicate 6 | Replicate 7 | Replicate 8 | Replicate 9 |
| --- | --- | --- | --- | --- | --- | --- | --- | --- | --- |
| NT | 14,624 | 15,429 | 12,525 | 13,930 | 14,840 | 13,775 | 13,371 | 14,158 | 14,715 |
| Bare NPs | 10,317 | 9,585 | 10,365 | 9,555 | 8,085 | 10,215 | 9,491 | 9,158 | 8,052 |
| FZD7 NPs | 6,174 | 4,851 | 5,375 | 4,314 | 5,295 | 7,974 | 8,728 | 7,257 | 7,710 |
| CCNPs | 4,259 | 5,790 | 5,258 | 5,099 | 6,141 | 7,379 | 6,329 | 6,732 | 6,795 |

| **Mouse Body Weight (g)** | Specimen 1 | Specimen 2 | Specimen 3 | Specimen 4 | Specimen 5 |
|---|---|---|---|---|---|
| Saline - Day 0 | 18 | 18 | 17.6 | 19 | 18.6 |
| Saline - Day 7 | 18.7 | 18.2 | 18 | 19.5 | 18.8 |
| Saline - Day 14 | 18.7 | 18 | 18.4 | 19.6 | 18.5 |
| Saline - Day 21 | 18.6 | 18.2 | 18.4 | 20 | 18.4 |
| Saline - Day 28 | 18.3 | 18.5 | 18 | 19.6 | 18.9 |
| | Specimen 1 | Specimen 2 | Specimen 3 | Specimen 4 | Specimen 5 |
| Free DOX - Day 0 | 18.8 | 18.4 | 19.6 | 20.6 | 18.5 |
| Free DOX - Day 7 | 19 | 19 | 19 | 20.3 | 18.8 |
| Free DOX - Day 14 | 18.8 | 18.9 | 19.2 | 20.3 | 18.5 |
| Free DOX - Day 21 | 19 | 19 | 19.3 | 20.3 | 19 |
| Free DOX - Day 28 | 19.3 | 19.2 | 19.7 | 20.6 | 18.9 |
| | Specimen 1 | Specimen 2 | Specimen 3 | Specimen 4 | Specimen 5 |
| Bare NPs - Day 0 | 18 | 18.5 | 18.2 | 18.6 | 18.9 |
| Bare NPs - Day 7 | 18.2 | 18.4 | 18.5 | 18.1 | 19 |
| Bare NPs - Day 14 | 18.5 | 18.6 | 18.7 | 18.3 | 19.1 |
| Bare NPs - Day 21 | 18.7 | 18.2 | 19.1 | 18.6 | 19.2 |
| Bare NPs - Day 28 | 18.8 | 18.8 | 18.6 | 18.5 | 19.6 |
| | Specimen 1 | Specimen 2 | Specimen 3 | Specimen 4 | Specimen 5 |
| FZD7 NPs - Day 0 | 19.2 | 18.5 | 19.1 | 17.6 | 20 |
| FZD7 NPs - Day 7 | 18.9 | 18 | 19.2 | 18 | 19.8 |
| FZD7 NPs - Day 14 | 19.4 | 18.8 | 19.5 | 18.2 | 20.4 |
| FZD7 NPs - Day 21 | 19.5 | 19.1 | 19.8 | 18.5 | 20.5 |
| FZD7 NPs - Day 28 | 19.5 | 18.9 | 19.5 | 18.2 | 20.4 |
| | Specimen 1 | Specimen 2 | Specimen 3 | Specimen 4 | Specimen 5 |
| CCNPs - Day 0 | 18.6 | 17.8 | 19.1 | 18.5 | 18.1 |
| CCNPs - Day 7 | 18.9 | 17.6 | 19.6 | 18.6 | 18 |
| CCNPs - Day 14 | 18.6 | 17.8 | 19.2 | 18.2 | 18 |
| CCNPs - Day 21 | 18.7 | 17.6 | 19 | 18.5 | 18.4 |
| CCNPs - Day 28 | 19.1 | 18 | 19.4 | 18.8 | 18.3 |

| **Tissue Weight (mg)** | Specimen 1 | Specimen 2 | Specimen 3 | Specimen 4 | Specimen 5 |
|---|---|---|---|---|---|
| Saline - Liver | 800 | 1030 | 930 | 950 | 840 |
| Saline - Spleen | 120 | 70 | 150 | 120 | 100 |
| Saline - Lungs | 150 | 210 | 180 | 120 | 110 |
| Saline - Kidneys | 280 | 310 | 300 | 270 | 270 |
| Saline - Heart | 110 | 110 | 110 | 90 | 110 |
| | Specimen 1 | Specimen 2 | Specimen 3 | Specimen 4 | Specimen 5 |
| Free DOX - Liver | 1140 | 890 | 870 | 880 | 940 |
| Free DOX - Spleen | 70 | 110 | 40 | 60 | 90 |
| Free DOX - Lungs | 140 | 180 | 110 | 100 | 140 |
| Free DOX - Kidneys | 280 | 240 | 250 | 270 | 280 |
| Free DOX - Heart | 130 | 110 | 120 | 110 | 100 |
| | Specimen 1 | Specimen 2 | Specimen 3 | Specimen 4 | Specimen 5 |
| Bare NPs - Liver | 990 | 1000 | 1000 | 1020 | 910 |
| Bare NPs - Spleen | 80 | 100 | 110 | 100 | 110 |
| Bare NPs - Lungs | 130 | 110 | 150 | 160 | 150 |
| Bare NPs - Kidneys | 220 | 310 | 290 | 270 | 270 |
| Bare NPs - Heart | 110 | 120 | 140 | 120 | 120 |
| | Specimen 1 | Specimen 2 | Specimen 3 | Specimen 4 | Specimen 5 |
| FZD7 NPs - Liver | 800 | 970 | 920 | 1060 | 1020 |
| FZD7 NPs - Spleen | 60 | 80 | 100 | 130 | 70 |
| FZD7 NPs - Lungs | 110 | 120 | 160 | 100 | 130 |
| FZD7 NPs - Kidneys | 280 | 210 | 150 | 300 | 240 |
| FZD7 NPs - Heart | 120 | 120 | 110 | 130 | 110 |
| | Specimen 1 | Specimen 2 | Specimen 3 | Specimen 4 | Specimen 5 |
| CCNPs - Liver | 970 | 960 | 1170 | 910 | 970 |
| CCNPs - Spleen | 140 | 170 | 110 | 130 | 80 |
| CCNPs - Lungs | 190 | 120 | 140 | 140 | 110 |
| CCNPs - Kidneys | 280 | 300 | 250 | 260 | 220 |
| CCNPs - Heart | 120 | 90 | 90 | 120 | 90 |

| **Cell Count (10^6/uL)** | Specimen 1 | Specimen 2 | Specimen 3 | Specimen 4 | Specimen 5 |
|---|---|---|---|---|---|
| Saline - RBC | 8.88 | 10.66 | 10.46 | 9.25 | 10.35 |
| Free DOX - RBC | 8.56 | 9.65 | 10.56 | 9.63 | 9.10 |
| Bare NPs - RBC | 10.32 | 9.84 | 8.75 | 9.32 | 10.10 |
| FZD7 NPs - RBC | 9.36 | 8.98 | 9.52 | 9.36 | 6.58 |
| CCNPs - RBC | 7.58 | 9.99 | 10.83 | 10.56 | 10.25 |
| **Cell Count (10^3/uL)** | Specimen 1 | Specimen 2 | Specimen 3 | Specimen 4 | Specimen 5 |
| Saline - WBC | 10.66 | 9.16 | 8.32 | 10.56 | 10.86 |
| Free DOX - WBC | 8.43 | 9.81 | 8.36 | 7.56 | 8.67 |
| Bare NPs - WBC | 8.94 | 9.82 | 8.80 | 9.54 | 9.35 |
| FZD7 NPs - WBC | 7.70 | 10.78 | 6.82 | 5.81 | 10.26 |
| CCNPs - WBC | 7.74 | 10.19 | 9.89 | 10.07 | 9.02 |
| **Cell Count (10^3/uL)** | Specimen 1 | Specimen 2 | Specimen 3 | Specimen 4 | Specimen 5 |
| Saline - Lymphocytes | 8.42 | 7.25 | 6.22 | 8.54 | 8.89 |
| Free DOX - Lymphocytes | 5.89 | 7.56 | 6.24 | 5.66 | 6.36 |
| Bare NPs - Lymphocytes | 7.24 | 7.96 | 6.95 | 7.25 | 7.47 |
| FZD7 NPs - Lymphocytes | 6.05 | 8.49 | 5.24 | 4.58 | 7.54 |
| CCNPs - Lymphocytes | 5.24 | 7.65 | 7.63 | 8.24 | 6.69 |
| **Cell Count (10^3/uL)** | Specimen 1 | Specimen 2 | Specimen 3 | Specimen 4 | Specimen 5 |
| Saline - Monocytes | 0.70 | 0.68 | 0.54 | 0.36 | 0.54 |
| Free DOX - Monocytes | 0.85 | 0.56 | 0.26 | 0.54 | 0.46 |
| Bare NPs - Monocytes | 0.65 | 0.61 | 0.56 | 0.84 | 0.68 |
| FZD7 NPs - Monocytes | 0.54 | 0.25 | 0.54 | 0.24 | 0.84 |
| CCNPs - Monocytes | 0.85 | 0.69 | 0.84 | 0.54 | 0.88 |
| **Cell Count (10^3/uL)** | Specimen 1 | Specimen 2 | Specimen 3 | Specimen 4 | Specimen 5 |
| Saline - Neutrophils | 1.54 | 1.23 | 1.56 | 1.66 | 1.43 |
| Free DOX - Neutrophils | 1.69 | 1.69 | 1.86 | 1.36 | 1.85 |
| Bare NPs - Neutrophils | 1.05 | 1.25 | 1.29 | 1.45 | 1.20 |
| FZD7 NPs - Neutrophils | 1.11 | 2.04 | 1.04 | 0.99 | 1.88 |
| CCNPs - Neutrophils | 1.65 | 1.85 | 1.42 | 1.29 | 1.45 |
| **Cell Count (10^3/uL)** | Specimen 1 | Specimen 2 | Specimen 3 | Specimen 4 | Specimen 5 |
| Saline - Platelets | 650 | 806 | 450 | 560 | 950 |
| Free DOX - Platelets | 759 | 698 | 856 | 485 | 870 |
| Bare NPs - Platelets | 856 | 965 | 756 | 824 | 635 |
| FZD7 NPs - Platelets | 960 | 860 | 870 | 780 | 690 |
| CCNPs - Platelets | 754 | 865 | 625 | 684 | 623 |
| **AST (ng/mL)** | Specimen 1 | Specimen 2 | Specimen 3 | Specimen 4 | Specimen 5 |
| Saline | 432.00 | 332.00 | 285.00 | 251.00 | 400.00 |
| Free DOX | 520.00 | 285.00 | 412.00 | 365.00 | 390.00 |
| Bare NPs | 368.00 | 420.00 | 530.00 | 622.00 | 368.00 |
| FZD7 NPs | 295.00 | 425.00 | 369.00 | 561.00 | 456.00 |
| CCNPs | 368.00 | 540.00 | 365.00 | 400.00 | 298.00 |
| **ALT (ng/mL)** | Specimen 1 | Specimen 2 | Specimen 3 | Specimen 4 | Specimen 5 |
| Saline | 100.00 | 75.00 | 58.00 | 65.00 | 112.00 |
| Free DOX | 108.00 | 87.00 | 85.00 | 155.00 | 55.00 |
| Bare NPs | 154.00 | 112.00 | 89.00 | 160.00 | 103.00 |
| FZD7 NPs | 98.00 | 140.00 | 123.00 | 65.00 | 94.00 |
| CCNPs | 120.00 | 88.00 | 96.00 | 102.00 | 95.00 |

| **Mean Radiant Efficiency Raw (Fluorescence** | Sample 1 | Sample 2 | Sample 3 | Sample 4 | Sample 5 | Sample 6 | | | | | | |
|---|---|---|---|---|---|---|---|---|---|---|---|---|
| Saline - Liver | 8.97E+06 | 9.25E+06 | 6.67E+06 | 8.75E+06 | 8.68E+06 | ####### | | | | | | |
| Bare NPs - Liver | 2.28E+07 | 2.73E+07 | 2.33E+07 | 2.12E+07 | 3.28E+07 | ####### | | | | | | |
| FZD7 NPs - Liver | 4.10E+07 | 3.69E+07 | 4.57E+07 | 4.11E+07 | 4.57E+07 | ####### | | | | | | |
| CCNPs - Liver | 3.01E+07 | 3.95E+07 | 4.01E+07 | 4.58E+07 | 5.68E+07 | ####### | | | | | | |
| | Sample 1 | Sample 2 | Sample 3 | Sample 4 | Sample 5 | Sample 6 | | | | | | |
| Saline - Spleen | 4.40E+06 | 4.39E+06 | 3.61E+06 | 3.73E+06 | 3.32E+06 | ####### | | | | | | |
| Bare NPs - Spleen | 8.49E+06 | 5.97E+06 | 5.74E+06 | 5.06E+06 | 5.87E+06 | ####### | | | | | | |
| FZD7 NPs - Spleen | 5.42E+06 | 7.00E+06 | 7.63E+06 | 7.28E+06 | 9.37E+06 | ####### | | | | | | |
| CCNPs - Spleen | 1.48E+07 | 1.28E+07 | 1.24E+07 | 9.82E+06 | 1.87E+07 | ####### | | | | | | |
| | Sample 1 | Sample 2 | Sample 3 | Sample 4 | Sample 5 | Sample 6 | | | | | | |
| Saline - Lungs | 3.68E+06 | 3.06E+06 | 3.18E+06 | 2.39E+06 | 3.98E+06 | ####### | | | | | | |
| Bare NPs - Lungs | 5.07E+06 | 5.35E+06 | 5.87E+06 | 4.02E+06 | 5.42E+06 | ####### | | | | | | |
| FZD7 NPs - Lungs | 7.99E+06 | 6.92E+06 | 8.11E+06 | 4.41E+06 | 7.38E+06 | ####### | | | | | | |
| CCNPs - Lungs | 5.20E+06 | 7.15E+06 | 5.53E+06 | 6.01E+06 | 5.69E+06 | ####### | | | | | | |
| | Sample 1 | Sample 2 | Sample 3 | Sample 4 | Sample 5 | Sample 6 | Sample 7 | Sample 8 | Sample 9 | Sample 10 | Sample 11 | Sample 12 |
| Saline - Kidneys | 6.81E+06 | 4.32E+06 | 6.42E+06 | 6.93E+06 | 4.47E+06 | ####### | 4.34E+06 | 5.22E+06 | 5.74E+06 | 4.89E+06 | 4.35E+06 | 5.09E+06 |
| Bare NPs - Kidneys | 7.60E+06 | 6.18E+06 | 5.40E+06 | 6.46E+06 | 6.39E+06 | ####### | 4.90E+06 | 6.00E+06 | 5.81E+06 | 7.34E+06 | 9.90E+06 | 8.34E+06 |
| FZD7 NPs - Kidneys | 1.13E+07 | 1.16E+07 | 1.10E+07 | 1.31E+07 | 8.66E+06 | ####### | 9.49E+06 | 1.00E+07 | 1.35E+07 | 1.73E+07 | 1.32E+07 | 1.36E+07 |
| CCNPs - Kidneys | 9.85E+06 | 1.01E+07 | 1.03E+07 | 1.20E+07 | 1.07E+07 | ####### | 1.28E+07 | 1.36E+07 | 1.39E+07 | 1.55E+07 | 1.24E+07 | 1.24E+07 |
| | Sample 1 | Sample 2 | Sample 3 | Sample 4 | Sample 5 | Sample 6 | | | | | | |
| Saline - Heart | 3.31E+06 | 3.34E+06 | 2.36E+06 | 2.92E+06 | 3.71E+06 | ####### | | | | | | |
| Bare NPs - Heart | 4.28E+06 | 2.82E+06 | 3.34E+06 | 3.99E+06 | 4.20E+06 | ####### | | | | | | |
| FZD7 NPs - Heart | 4.97E+06 | 3.25E+06 | 2.98E+06 | 3.67E+06 | 5.98E+06 | ####### | | | | | | |
| CCNPs - Heart | 3.42E+06 | 3.29E+06 | 4.76E+06 | 3.88E+06 | 3.34E+06 | ####### | | | | | | |
| | Sample 1 | Sample 2 | Sample 3 | Sample 4 | Sample 5 | Sample 6 | | | | | | |
| Saline - Tumor | 1.84E+07 | 1.22E+07 | 9.47E+06 | 8.56E+06 | 9.42E+06 | ####### | | | | | | |
| Bare NPs - Tumor | 1.73E+07 | 1.49E+07 | 1.53E+07 | 2.68E+07 | 2.04E+07 | ####### | | | | | | |
| FZD7 NPs - Tumor | 3.00E+07 | 3.75E+07 | 1.91E+07 | 2.13E+07 | 2.60E+07 | ####### | | | | | | |
| CCNPs - Tumor | 3.33E+07 | 4.41E+07 | 6.02E+07 | 3.16E+07 | 2.05E+07 | ####### | | | | | | |

| **Average Fluorescence per Tissue weight (mg)** | Sample 1 | Sample 2 | Sample 3 | Sample 4 | Sample 5 | Sample 6 |
|---|---|---|---|---|---|---|
| Saline - Liver | 0.00 | 0.00 | 0.00 | 0.00 | 0.00 | 0.00 |
| Bare NPs - Liver | 1.15 | 1.20 | 1.10 | 1.08 | 1.29 | 1.23 |
| FZD7 NPs - Liver | 1.51 | 1.43 | 1.40 | 1.54 | 1.24 | 1.58 |
| CCNPs - Liver | 1.63 | 1.60 | 1.43 | 1.48 | 1.74 | 1.58 |
| | Sample 1 | Sample 2 | Sample 3 | Sample 4 | Sample 5 | Sample 6 |
| Saline - Spleen | 0.00 | 0.00 | 0.00 | 0.00 | 0.00 | 0.00 |
| Bare NPs - Spleen | 0.49 | 0.50 | 0.31 | 0.33 | 0.38 | 0.54 |
| FZD7 NPs - Spleen | 0.79 | 0.66 | 0.69 | 0.75 | 0.64 | 0.66 |
| CCNPs - Spleen | 1.14 | 0.90 | 0.89 | 0.71 | 0.79 | 1.11 |
| | Sample 1 | Sample 2 | Sample 3 | Sample 4 | Sample 5 | Sample 6 |
| Saline - Lungs | 0.00 | 0.00 | 0.00 | 0.00 | 0.00 | 0.00 |
| Bare NPs - Lungs | 0.05 | 0.08 | 0.05 | 0.02 | 0.01 | 0.02 |
| FZD7 NPs - Lungs | 0.07 | 0.08 | 0.21 | 0.07 | 0.11 | 0.07 |
| CCNPs - Lungs | 0.16 | 0.00 | 0.21 | 0.02 | 0.02 | 0.03 |
| | Sample 1 | Sample 2 | Sample 3 | Sample 4 | Sample 5 | Sample 6 |
| Saline - Kidneys | 0.00 | 0.00 | 0.00 | 0.00 | 0.00 | 0.00 |
| Bare NPs - Kidneys | 0.298 | 0.285 | 0.323 | 0.348 | 0.098 | 0.148 |
| FZD7 NPs - Kidneys | 0.273 | 0.435 | 0.398 | 0.485 | 0.385 | 0.423 |
| CCNPs - Kidneys | 0.523 | 0.810 | 0.423 | 0.510 | 0.510 | 0.573 |
| | Sample 1 | Sample 2 | Sample 3 | Sample 4 | Sample 5 | Sample 6 |
| Saline - Heart | 0.00 | 0.00 | 0.00 | 0.00 | 0.00 | 0.00 |
| Bare NPs - Heart | 0.09 | 0.07 | 0.08 | 0.03 | 0.04 | 0.07 |
| FZD7 NPs - Heart | 0.14 | 0.11 | 0.08 | 0.06 | 0.14 | 0.12 |
| CCNPs - Heart | 0.05 | 0.03 | 0.06 | 0.12 | 0.12 | 0.11 |
| | Sample 1 | Sample 2 | Sample 3 | Sample 4 | Sample 5 | Sample 6 |
| Saline - Tumor | 0.000 | 0.000 | 0.000 | 0.000 | 0.000 | 0.000 |
| Bare NPs - Tumor | 0.033 | 0.000 | 0.108 | 0.033 | 0.046 | 0.000 |
| FZD7 NPs - Tumor | 0.121 | 0.158 | 0.096 | 0.046 | 0.121 | 0.008 |
| CCNPs - Tumor | 0.183 | 0.146 | 0.225 | 0.158 | 0.158 | 0.171 |

| **Total Fluorescence per Organ** | Sample 1 | Sample 2 | Sample 3 | Sample 4 | Sample 5 | Sample 6 |
|---|---|---|---|---|---|---|
| Saline - Liver | 0 | 0 | 0 | 0 | 0 | 0 |
| Bare NPs - Liver | 1550 | 1617 | 1482 | 1449 | 1734 | 1650 |
| FZD7 NPs - Liver | 1931 | 1820 | 1788 | 1963 | 1580 | 2011 |
| CCNPs - Liver | 2081 | 2049 | 1825 | 1889 | 2225 | 2017 |
| | Sample 1 | Sample 2 | Sample 3 | Sample 4 | Sample 5 | Sample 6 |
| Saline - Spleen | 0 | 0 | 0 | 0 | 0 | 0 |
| Bare NPs - Spleen | 73 | 75 | 47 | 49 | 57 | 81 |
| FZD7 NPs - Spleen | 125 | 105 | 109 | 119 | 101 | 105 |
| CCNPs - Spleen | 199 | 158 | 156 | 125 | 138 | 195 |
| | Sample 1 | Sample 2 | Sample 3 | Sample 4 | Sample 5 | Sample 6 |
| Saline - Lungs | 0 | 0 | 0 | 0 | 0 | 0 |
| Bare NPs - Lungs | 13 | 24 | 13 | 6 | 2 | 6 |
| FZD7 NPs - Lungs | 21 | 25 | 61 | 21 | 32 | 21 |
| CCNPs - Lungs | 39 | 0 | 51 | 5 | 5 | 8 |
| | Sample 1 | Sample 2 | Sample 3 | Sample 4 | Sample 5 | Sample 6 |
| Saline - Kidneys | 0 | 0 | 0 | 0 | 0 | 0 |
| Bare NPs - Kidneys | 92 | 88 | 99 | 107 | 30 | 45 |
| FZD7 NPs - Kidneys | 96 | 152 | 139 | 170 | 135 | 148 |
| CCNPs - Kidneys | 160 | 247 | 129 | 156 | 156 | 175 |
| | Sample 1 | Sample 2 | Sample 3 | Sample 4 | Sample 5 | Sample 6 |
| Saline - Heart | 0 | 0 | 0 | 0 | 0 | 0 |
| Bare NPs - Heart | 13 | 9 | 10 | 3 | 5 | 9 |
| FZD7 NPs - Heart | 18 | 12 | 8 | 6 | 15 | 13 |
| CCNPs - Heart | 7 | 3 | 7 | 15 | 17 | 12 |
| | Sample 1 | Sample 2 | Sample 3 | Sample 4 | Sample 5 | Sample 6 |
| Saline - Tumor | 0 | 0 | 0 | 0 | 0 | 0 |
| Bare NPs - Tumor | 26 | 0 | 85 | 26 | 36 | 0 |
| FZD7 NPs - Tumor | 104 | 136 | 82 | 39 | 104 | 7 |
| CCNPs - Tumor | 169 | 135 | 208 | 146 | 146 | 158 |

| **Tumor Volume (mm^3)** | Specimen 1 | Specimen 2 | Specimen 3 | Specimen 4 | Specimen 5 | Specimen 6 | Specimen 7 |
| --- | --- | --- | --- | --- | --- | --- | --- |
| Saline - Week 0 | 52 | 82 | 56 | 15 | 56 | 49 | 49 |
| Free DOX - Week 0 | 50 | 89 | 72 | 59 | 47 | 44 | 36 |
| Bare NPs - Week 0 | 69 | 49 | 44 | 25 | 50 | 31 | 89 |
| FZD7 NPs - Week 0 | 31 | 16 | 35 | 31 | 65 | 36 | 45 |
| CCNPs - Week 0 | 60 | 45 | 35 | 36 | 10 | 25 | 15 |
| | Specimen 1 | Specimen 2 | Specimen 3 | Specimen 4 | Specimen 5 | Specimen 6 | Specimen 7 |
| Saline - Week 1 | 247 | 217 | 313 | 95 | 83 | 134 | 290 |
| Free DOX - Week 1 | 77 | 234 | 127 | 159 | 133 | 127 | 131 |
| Bare NPs - Week 1 | 119 | 143 | 92 | 67 | 118 | 68 | 252 |
| FZD7 NPs - Week 1 | 60 | 29 | 66 | 45 | 131 | 72 | 67 |
| CCNPs - Week 1 | 65 | 103 | 55 | 78 | 16 | 49 | 30 |
| | Specimen 1 | Specimen 2 | Specimen 3 | Specimen 4 | Specimen 5 | Specimen 6 | Specimen 7 |
| Saline - Week 2 | 249 | 372 | 554 | 137 | 166 | 227 | 341 |
| Free DOX - Week 2 | 153 | 414 | 225 | 311 | 263 | 204 | 209 |
| Bare NPs - Week 2 | 174 | 249 | 208 | 96 | 169 | 120 | 229 |
| FZD7 NPs - Week 2 | 116 | 60 | 138 | 75 | 207 | 107 | 81 |
| CCNPs - Week 2 | 143 | 135 | 108 | 85 | 45 | 61 | 59 |
| | Specimen 1 | Specimen 2 | Specimen 3 | Specimen 4 | Specimen 5 | Specimen 6 | Specimen 7 |
| Saline - Week 3 | 906 | 875 | 1512 | 290 | 299 | 331 | 588 |
| Free DOX - Week 3 | 229 | 800 | 336 | 562 | 496 | 296 | 473 |
| Bare NPs - Week 3 | 380 | 395 | 348 | 239 | 340 | 268 | 637 |
| FZD7 NPs - Week 3 | 153 | 150 | 277 | 246 | 549 | 221 | 110 |
| CCNPs - Week 3 | 256 | 188 | 127 | 56 | 112 | 78 | 125 |
| | Specimen 1 | Specimen 2 | Specimen 3 | Specimen 4 | Specimen 5 | Specimen 6 | Specimen 7 |
| Saline - Week 4 | 1683 | 1453 | 3008 | 1136 | 1047 | 1146 | 1342 |
| Free DOX - Week 4 | 966 | 1733 | 853 | 1609 | 1457 | 735 | 1798 |
| Bare NPs - Week 4 | 1919 | 2627 | 1603 | 862 | 895 | 694 | 1136 |
| FZD7 NPs - Week 4 | 735 | 616 | 1650 | 1293 | 2375 | 923 | 750 |
| CCNPs - Week 4 | 548 | 353 | 366 | 146 | 331 | 274 | 224 |

| **Ki67+ Staining** | Specimen 1 | Specimen 2 | Specimen 3 | Specimen 4 | Specimen 5 | Specimen 6 | Specimen 7 |
| --- | --- | --- | --- | --- | --- | --- | --- |
| Saline | 95 | 85 | 86 | 82 | 69 | 63 | 71 |
| Free DOX | 55 | 56 | 54 | 59 | 49 | 48 | 56 |
| Bare NPs | 56 | 44 | 54 | 48 | 51 | 67 | 59 |
| FZD7 NPs | 41 | 32 | 38 | 27 | 57 | 40 | 26 |
| CCNPs | 24 | 28 | 36 | 33 | 33 | 35 | 27 |

| **aCasp3 + Staining** | Specimen 1 | Specimen 2 | Specimen 3 | Specimen 4 | Specimen 5 | Specimen 6 | Specimen 7 |
| --- | --- | --- | --- | --- | --- | --- | --- |
| Saline | 13 | 21 | 10 | 7 | 12 | 7 | 12 |
| Free DOX | 60 | 41 | 42 | 51 | 26 | 40 | 33 |
| Bare NPs | 30 | 54 | 43 | 57 | 51 | 50 | 50 |
| FZD7 NPs | 57 | 37 | 50 | 72 | 47 | 49 | 44 |
| CCNPs | 59 | 65 | 67 | 57 | 55 | 76 | 83 |

| **Tumor Weight (mg)** | Specimen 1 | Specimen 2 | Specimen 3 | Specimen 4 | Specimen 5 | Specimen 6 | Specimen 7 |
| --- | --- | --- | --- | --- | --- | --- | --- |
| Saline | 1236 | 1176 | 1934 | 986 | 1000 | 1245 | 1186 |
| Free DOX | 637 | 1450 | 602 | 1271 | 973 | 560 | 1416 |
| Bare NPs | 1064 | 1434 | 1010 | 909 | 840 | 612 | 918 |
| FZD7 NPs | 450 | 465 | 972 | 928 | 1040 | 640 | 667 |
| CCNPs | 457 | 275 | 347 | 174 | 255 | 228 | 197 |

| **Metastasis Fraction %** | Specimen 1 | Specimen 2 | Specimen 3 | Specimen 4 | Specimen 5 | Specimen 6 | Specimen 7 |
|---|---|---|---|---|---|---|---|
| Saline | 43.42 | 36.4 | 45.9 | 35.33 | 36.41 | 39.06 | 28.42 |
| Free DOX | 19.64 | 43 | 28.29 | 32.33 | 33.88 | 24.77 | 30.04 |
| Bare NPs | 26.86 | 34.12 | 41.68 | 34.48 | 30.01 | 31.01 | 32.16 |
| FZD7 NPs | 13.03 | 12.16 | 29.76 | 18.17 | 25.24 | 28.1 | 21.1 |
| CCNPs | 8.74 | 15.67 | 13.1 | 16.05 | 17.07 | 15.77 | 14.07 |

| **Lung Weight (mg)** | Specimen 1 | Specimen 2 | Specimen 3 | Specimen 4 | Specimen 5 | Specimen 6 | Specimen 7 |
|---|---|---|---|---|---|---|---|
| Saline | 184 | 194 | 200 | 201 | 184 | 198 | 185 |
| Free DOX | 188 | 145 | 168 | 139 | 133 | 169 | 195 |
| Bare NPs | 165 | 128 | 174 | 176 | 179 | 185 | 139 |
| FZD7 NPs | 128 | 165 | 164 | 184 | 188 | 128 | 135 |
| CCNPs | 165 | 134 | 142 | 114 | 126 | 140 | 138 |

| **Spleen Weight (mg)** | Specimen 1 | Specimen 2 | Specimen 3 | Specimen 4 | Specimen 5 | Specimen 6 | Specimen 7 |
|---|---|---|---|---|---|---|---|
| Saline | 416 | 612 | 480 | 367 | 569 | 478 | 542 |
| Free DOX | 350 | 577 | 410 | 495 | 470 | 355 | 448 |
| Bare NPs | 368 | 470 | 460 | 380 | 367 | 320 | 294 |
| FZD7 NPs | 212 | 312 | 480 | 460 | 299 | 256 | 231 |
| CCNPs | 290 | 255 | 255 | 153 | 151 | 175 | 182 |

| **Radiant Efficiency (Fluorescence)** | Sample 1 | Sample 2 | Sample 3 |
| --- | --- | --- | --- |
| Bare NPs - Non Tumor | 1.34E+07 | 1.35E+07 | 1.56E+07 |
| CCNPs - Non Tumor | 1.23E+07 | 1.73E+07 | 1.38E+07 |
| Bare NPs - Tumor | 1.16E+07 | 1.51E+07 | 2.03E+07 |
| CCNPs - Tumor | 2.07E+07 | 2.59E+07 | 2.68E+07 |

| **Total Flux (Luminescence)** | Sample 1 | Sample 2 | Sample 3 | Sample 4 | Sample 5 | Sample 6 | Sample 7 | Sample 8 |
| --- | --- | --- | --- | --- | --- | --- | --- | --- |
| Saline - Week 1 | 2.99E+05 | 3.86E+08 | 4.38E+04 | 6.44E+05 | 1.40E+05 | 3.30E+06 | 2.34E+05 | |
| CCNPs Week 1 | 4.84E+08 | 4.81E+07 | 3.15E+05 | 4.61E+05 | 8.38E+08 | 1.07E+06 | 9.46E+07 | 5.21E+05 |
| Saline - Week 2 | 1.14E+05 | 2.12E+09 | 4.38E+08 | 1.87E+05 | 7.12E+05 | 8.02E+07 | 3.14E+06 | |
| CCNPs Week 2 | 3.07E+08 | 7.34E+08 | 1.78E+04 | 4.25E+08 | 5.40E+08 | 1.24E+08 | 2.55E+07 | 1.24E+05 |
| Saline - Week 3 | 4.85E+05 | 6.16E+09 | 7.07E+08 | 6.95E+05 | 1.26E+06 | 1.63E+08 | 2.12E+07 | |
| CCNPs Week 3 | 1.08E+08 | 3.50E+08 | 5.66E+04 | 1.27E+08 | 4.76E+07 | 2.24E+07 | 3.17E+06 | 5.12E+04 |
| Saline - Week 4 | 4.04E+06 | 1.24E+10 | 7.52E+08 | 3.44E+08 | 1.76E+07 | 2.70E+08 | 1.20E+08 | |
| CCNPs Week 4 | 2.52E+07 | 2.75E+07 | 4.79E+04 | 9.27E+07 | | | | |

| **Cross-sectional Bone Area (mm^2)** | Sample 1 | Sample 2 | Sample 3 | Sample 4 | Sample 5 | Sample 6 | Sample 7 |
| --- | --- | --- | --- | --- | --- | --- | --- |
| Saline - Week 1 | 4.01 | 4.35 | 4.20 | 4.63 | 4.63 | 4.86 | 5.24 |
| CCNPs - Week 1 | 5.10 | 5.28 | 5.08 | 4.59 | 4.47 | 4.46 | |
| Saline - Week 2 | 3.71 | 4.15 | 4.45 | 4.05 | 3.93 | 4.60 | 5.27 |
| CCNPs - Week 2 | 4.76 | 4.73 | 4.81 | 4.24 | 4.41 | 3.24 | |
| Saline - Week 3 | 3.51 | 5.13 | 3.83 | 4.18 | 4.82 | 3.91 | 4.26 |
| CCNPs - Week 3 | 5.42 | 5.25 | 4.78 | 3.47 | 4.16 | 3.60 | |
| Saline - Week 4 | 4.37 | 4.74 | 3.45 | 3.52 | 4.71 | 3.52 | 3.16 |
| CCNPs - Week 4 | 5.75 | 4.88 | 5.08 | 3.74 | 4.72 | 4.09 | |

| **% Bone Volume (mm^3)** | Sample 1 | Sample 2 | Sample 3 | Sample 4 | Sample 5 | Sample 6 |
| --- | --- | --- | --- | --- | --- | --- |
| Saline - Week 1 | 2.56 | 2.31 | 2.22 | 2.45 | 2.57 | 2.78 |
| CCNPs - Week 1 | 2.70 | 2.80 | 2.69 | 2.44 | 2.37 | 2.37 |
| Saline - Week 2 | 1.97 | 2.20 | 2.36 | 2.15 | 2.44 | 2.79 |
| CCNPs - Week 2 | 2.52 | 2.51 | 2.55 | 2.25 | 2.34 | 1.72 |
| Saline - Week 3 | 1.86 | 2.72 | 2.03 | 2.21 | 2.07 | 2.17 |
| CCNPs - Week 3 | 2.87 | 2.78 | 2.54 | 1.84 | 2.20 | 1.91 |
| Saline - Week 4 | 1.71 | 1.84 | 1.83 | 1.86 | 1.87 | 1.67 |
| CCNPs - Week 4 | 3.05 | 2.59 | 2.69 | 1.98 | 2.50 | 2.17 |

| **PMOI (mm^4)** | Sample 1 | Sample 2 | Sample 3 | Sample 4 | Sample 5 | Sample 6 |
| --- | --- | --- | --- | --- | --- | --- |
| Saline - Week 1 | 3.52 | 3.93 | 3.74 | 4.29 | 4.37 | 4.97 |
| CCNPs - Week 1 | 5.09 | 4.97 | 4.78 | 4.17 | 3.97 | 4.10 |
| Saline - Week 2 | 3.26 | 3.73 | 3.96 | 3.68 | 4.22 | 4.99 |
| CCNPs - Week 2 | 4.66 | 4.42 | 4.55 | 3.81 | 3.91 | 2.91 |
| Saline - Week 3 | 3.05 | 4.60 | 3.38 | 3.85 | 3.77 | 3.56 |
| CCNPs - Week 3 | 5.40 | 4.97 | 4.56 | 3.09 | 3.67 | 3.44 |
| Saline - Week 4 | 3.91 | 4.03 | 3.05 | 3.08 | 3.08 | 3.45 |
| CCNPs - Week 4 | 5.80 | 4.74 | 4.86 | 3.36 | 4.19 | 4.23 |
